# A Sensory Neuron-Incorporated Human Skin Equivalent for Evaluating Needle-Free Jet Injection of Neuroactive Compounds

**DOI:** 10.64898/2026.12.15.773858

**Authors:** Hao Wu, Alejandra Riveros Cortés, Santiago Saavedra Castaño, Abdul Mohizin, Maria Papageorgiou, Jaehyeon Kim, Britt M. H. A. Op den Kamp, Stefania M. H. Tuinder, Lorenzo Moroni, Paul Wieringa, David Fernandez Rivas

**Author notes:** Author to whom any correspondence should be addressed.

## Abstract

Sensory innervation plays an important role in cutaneous sensation and tissue homeostasis, yet the incorporation of spatially organized sensory neurons into human skin equivalents (HSEs) remains challenging. Existing neural skin models often lack control over axonal organization and provide limited opportunities to investigate neural responses within a skin environment. Here, we developed a HSE incorporating sensory neurospheres (SNs) derived from human induced pluripotent stem cells. The resulting construct combined a differentiated human epidermis, fibroblast-containing dermis, and spatially organized sensory axons within the skin model. The SNs exhibited characteristic sensory neuronal markers and extensive axonal outgrowth across the dermal compartment. The model was subsequently tested with a needle-free jet injection system to investigate neural and tissue responses to different compound delivery routes. Resiniferatoxin administration demonstrated that topical, needle, and needle-free jet delivery produced distinct effects on sensory axonal growth and epidermal integrity, with needle-free delivery enabling penetration into the deeper tissue while largely preserving epidermal morphology. Finally, needle-free delivery of 1% and 4% lidocaine hydrochloride demonstrated the potential of the platform to evaluate neural responses to a clinically relevant local anesthetic. Together, these findings demonstrate the potential of this SN-incorporated HSE platform for evaluating neural responses to injectable compounds while also reflecting the effects of delivery on surrounding skin tissue.

## 1. Introduction

Skin is the largest organ of the human body and serves as a primary barrier between the body and the external environment [1]. It is extensively innervated by peripheral sensory nerves, which detect thermal, tactile, painful, and pruritic stimuli and transmit sensory information to the central nervous system to regulate physiological and behavioral responses [2]. Cutaneous nerves form a highly organized network throughout the skin. In the reticular dermis, nerve fibers form branching plexuses and innervate structures such as hair follicles, while additional fibers extend toward the papillary dermis and form a superficial nerve plexus [3,4]. Some free nerve endings further extend into the epidermis, where they interact with specialized sensory receptors and respond to environmental stimuli [5]. Beyond sensory perception, cutaneous nerves contribute to tissue homeostasis and immune regulation through interactions with resident skin cells and immune cells. For example, sensory neurons have been shown to influence keratinocyte proliferation and participate in innate immune responses through the recognition of pathogen-associated molecular patterns [6,7]. Disruption of these neural–cutaneous interactions has also been implicated in various skin diseases. In atopic dermatitis, increased nociceptor density and neuronal sensitization can lower the threshold for sensory activation, contributing to heightened pain and itch [8,9]. Similarly, diabetic neuropathy can impair cutaneous sensation and wound healing, highlighting the importance of peripheral nerves in maintaining healthy skin function [10].

Animal models have traditionally been used to investigate skin physiology and disease mechanisms [11,12]. However, species differences and increasing ethical concerns have encouraged the development of human skin equivalents (HSEs). HSEs are in vitro models fabricated using tissue engineering techniques to recapitulate human skin environments and provide platforms for studying skin physiology, disease mechanisms, and drug responses [5,13]. Conventional HSEs typically consist of a keratinocyte-differentiated epidermal layer with a fibroblast-containing dermal compartment [14]. Depending on the intended application, additional cell types, including endothelial cells, melanocytes, and hair follicles, have been reported to be incorporated into the HSEs to better mimic the human skin microenvironment or model particular pathological conditions [5]. In contrast, the incorporation of neural components into HSEs remains relatively underdeveloped, largely due to the challenges of introducing mature and functional neural cells into a three-dimensional (3D) skin construct. Previous studies have incorporated human neural stem cells (NSCs) into HSEs and demonstrated altered inflammatory responses compared with non-neural HSEs [15]. Other approaches have used compartmentalized skin-on-chip systems to spatially separate neural and skin components and shown the chip application in drug screening [16]. However, existing neural skin models often lack the spatial organization of native cutaneous nerves or provide limited control over axonal outgrowth within the skin construct. Therefore, there is a need for developing biofabrication strategies that can incorporate sensory neural components into HSEs while providing defined and reproducible guidance for axonal growth, thereby more closely recapitulating the spatial organization of peripheral nerves within human skin.

Templating provides a feasible approach for generating defined structures within hydrogel constructs. In this strategy, a template is embedded within the hydrogel before or during gel crosslinking and remains in place during subsequent culture [17,18]. The template can then be selectively removed when required, leaving predefined patterns within the hydrogel for subsequent usage. Advances in biomaterials and biofabrication have enabled the use of different materials to generate such structures. For example, crosslinked alginate has been used to generate microchannels within the dermal compartment of skin constructs.

Following gel formation, the alginate could be dissolved using sodium citrate, generating defined channels that allow endothelial cell seeding and subsequent perfusion, thereby providing control over the geometry of the engineered vascular network [18].

SN-incorporated HSEs could provide useful platforms for research in dermatology, neuroscience, and toxicity testing, particularly for evaluating neural responses within a human skin microenvironment. Among clinically relevant applications, local anesthetic agents are widely used for topical anesthesia, local infiltration, and peripheral nerve blocks, where they are intentionally delivered to or around peripheral sensory nerves to produce temporary loss of sensation [19,20]. Although generally considered safe at clinically appropriate concentrations, local anesthetics can exert direct neurotoxic effects at sufficiently high concentrations or following prolonged exposure [19,21], highlighting the need to evaluate their effects on peripheral sensory neurons within a physiologically relevant tissue context. Importantly, the biological response to a compound depends not only on its concentration but also on how it is delivered to the tissue. Conventional needle injection enables direct delivery into the tissue but inevitably involves mechanical penetration and causes local tissue injury [22]. Topical administration avoids mechanical injury but primarily applies to the superficial epidermal surface and may provide limited access to deeper neural structures. Needle-free jet injection (NFJI), in contrast, uses a high-velocity liquid jet to penetrate the skin without a needle, offering the potential for minimally invasive delivery [23–25]. In particular, laser-induced cavitation-based NFJI has emerged as a promising technique for controlled, small-volume delivery into the skin. In this approach, a focused continuous-wave (CW) laser generates a vapor bubble at the glass–liquid interface of a microfluidic chip, and the resulting bubble expansion forces liquid out of the chamber as a high-velocity microjet capable of penetrating the skin without a needle [26]. Compared with conventional spring- or gas-powered jet injectors, which typically deliver volumes on the order of 100 µL in a single high-impact event [25,27,28], CW laser-based LIC systems operate in the nanoliter regime, enabling repeated low-volume microjets that allow finer control over penetration depth while minimizing tissue disruption [29,30].

Previous studies have demonstrated the feasibility and repeatability of this jetting mechanism in homogeneous hydrogels and ex vivo skin [23,24,31], as well as the compatibility of laser exposure with the molecular stability of injected compounds, including lidocaine and DNA [32]. Despite the increasing potential of NFJI for skin drug delivery, its effects on cutaneous sensory neurons and the surrounding skin tissue remain poorly characterized. HSEs containing spatially organized sensory axons that are capable of supporting clinically relevant delivery routes could therefore provide a valuable platform for evaluating both compound-induced neural responses and tissue responses to different administration routes.

In this study, we developed a SN-incorporated HSE with axonal growth. Human induced pluripotent stem cells (iPSC)-derived SNs were incorporated into a 3D dermal matrix containing predefined axon-guiding channels and combined with a differentiated human epidermis. The model was integrated with a NFJI platform to investigate how different delivery routes influence sensory axons and epidermal integrity. Resiniferatoxin (RTX) was first used as a potent neurotoxic stimulus to establish the neural response of the model and to compare topical, needle, and needle-free jet administration. Lidocaine hydrochloride was subsequently used as a clinically relevant injectable compound to demonstrate the potential of the platform for evaluating neural responses to local anesthetics delivered by NFJI.

## 2. Materials and methods

### 2.1. Agarose microwell fabrication

A sterile 3% (w/v) agarose solution (Thermo Fisher Scientific) was prepared in phosphate buffered saline (PBS). Customized polydimethylsiloxane (PDMS) molds containing the negative pattern of microwells (500 μm diameter) were placed in the 6-well plate with the patterned surface facing upward and allowed to air dry. The molten agarose solution was poured over the mold until completely covered. To eliminate trapped air bubbles, the plate was centrifuged at 24,000 rpm for 1 min, followed by incubation at 4 °C for 45 min to allow gelation.

After solidification, the PDMS mold was carefully removed, and the agarose block was trimmed to fit into the 12-well plate. The agarose microwell was then rinsed twice with PBS, centrifuged again to remove residual air bubbles, and stored in PBS at 4 °C until use. One day before cell seeding, PBS was replaced with Dulbecco´s Modified Eagel Medium (DMEM)/F-12 medium (Thermo Fisher Scientific) and kept in the incubator at 37 °C, 5% CO2 overnight.

### 2.2. Neuronal differentiation and cell culture

#### 2.2.1 iPSC culture and differentiation into sensory neurospheres

The human iPSCs line LUMC0031iCTRL08 (Leiden University Medical Center iPSC Core Facility, the Netherlands) was maintained on 1% Geltrex (LDEV-Free Reduced Growth Factor Basement Membrane Matrix, Gibco) coated 6 well-plates in mTESR1 medium (STEMCELL Technologies). Cells were cultured at 37 °C in a humidified atmosphere containing 5% CO₂, with medium refreshed every other day. Colonies were passaged once weekly using Gentle Cell Dissociation Reagent (STEMCELL Technologies).

Differentiation of iPSCs into SNs was performed following a modified protocol adapted from Malheiro et al [33,34]. Briefly, iPSCs were dissociated using Accutase (STEMCELL Technologies) and seeded into agarose microwells at a density of 1 × 10⁵ cells per microwell in mTeSR1 medium supplemented with 10 μM Y-27632 and 1% (v/v) Geltrex. After 24 h, the medium was replaced with fresh mTeSR1 for an additional 24 h to promote neurosphere formation.

Neural induction was initiated by replacing the medium with Advanced RPMI 1640 (Thermo Fisher Scientific) supplemented with 1% Glutamax (Thermo Fisher Scientific), 100 nM LDN-193189 (Tocris), and 10 μM SB431542 (Tocris) for 48 h. Subsequently, the medium was exchanged for Advanced RPMI 1640 containing 1% Glutamax, 3 μM CHIR99021 (Tocris), and 1 μM retinoic acid (Tocris) for 4 days, with medium changes every other day. To further promote sensory neuron specification, neurospheres were cultured for an additional 48 h in Advanced RPMI 1640 supplemented with 1% Glutamax, 10 μM SU5402 (Tocris), and 10 μM DAPT (Tocris).

Finally, SNs were harvested and seeded into either well plates or skin chips coated with 1 µg mL^−1^ laminin (R&D systems) and 2 µg mL^−1^ poly-d-lysine (PDL, Sigma Aldrich). SNs were maintained in neural maturation medium (NMM) consisting of Neurobasal medium (Thermo Fisher Scientific) supplemented with 1% Glutamax, N21 max supplement (R&D Systems), and 100 ng mL⁻¹ human nerve growth factor (NGF, R&D Systems) for at least 3 days before subsequent experiments.

#### 2.2.2 Human skin cell culture

Primary human dermal fibroblasts (HDFs) and human epidermal keratinocytes (HEKs) were isolated from abdominal skin obtained as surgical waste from breast reconstruction procedures following approval by the Medical Ethics Review Committee (METC) azM/UM (2023-0017). Briefly, full-thickness skin samples were incubated overnight at 4 °C in 2.4 U mL⁻¹ Dispase II (Sigma-Aldrich) to separate the epidermis from the dermis. The epidermal layer was mechanically peeled from the dermis, minced into small pieces, and digested with 0.25% trypsin for 10 min at 37 °C. The cell suspension was filtered through a 70 μm cell strainer to obtain primary HEKs. For fibroblast isolation, the remaining dermal tissue was minced into approximately 1 mm³ fragments and digested with collagenase (Sigma-Aldrich) for 90 min at 37 °C. The digested suspension was filtered through a 70 μm cell strainer to collect primary HDFs.

HEKs were expanded in CnT-NX-E medium (CELLnTEC), whereas HDFs were cultured in DMEM supplemented with 10% (v/v) fetal bovine serum (FBS). All cells were maintained at 37 °C in a humidified incubator with 5% CO₂. HDFs up to passage 8 and HEKs up to passage 3 were used for all experiments.

### 2.3. Co-culture medium optimization

To establish SN-incorporated HSEs, a co-culture medium capable of supporting both SNs maturation and epidermal differentiation was optimized. The effects of different medium compositions were evaluated separately using a transwell skin model for keratinocytes and a two-dimensional (2D) SN culture.

#### 2.3.1. Evaluation of epidermal differentiation

A conventional transwell skin model was established following previously published protocol [33,35]. Briefly, the dermal layers were prepared in 12 mm transwell inserts with 0.4 μm polyester membranes (Corning) placed in 24-well plates. Neutralized collagen type I solution (4.0 mg mL⁻¹, Corning), consisting of collagen, 1× PBS, and DMEM containing 1 × 10⁵ HDFs mL⁻¹, was cast into each insert and allowed to crosslink at 37 °C for 30 min.

Following gelation, dermal constructs were cultured in DMEM supplemented with 10% FBS for 3 days. HEKs were then suspended in CnT-NX-E medium containing 2% Geltrex and seeded onto the collagen gels at a density of 1.8 × 10⁵ cells cm⁻². CnT-NX-E medium was added to the basolateral compartment, and HEKs were cultured submerged for 3 days to form a monolayer on the gel. Afterwards, the apical medium was removed and the cultures were transferred to an air-liquid interface (ALI) condition by supplying air-liquid interface medium (ALIM, CnT-PR-3D, CELLnTEC) exclusively to the basolateral compartment. The medium level was maintained below the epidermal surface throughout the culture period. To determine the optimal co-culture medium, ALI cultures were maintained for 10 days in media consisting of different volumetric ratios of NMM and ALIM (100:0, 75:25, 50:50, 25:75, and 0:100). At the end of the culture period, constructs were fixed in 4% paraformaldehyde (PFA) for 25 min at room temperature (RT), washed twice with PBS, and processed for cryosectioning as described in Section 2.6. Hematoxylin and eosin (H&E) staining was subsequently performed to evaluate epidermal morphology.

For quantitative analysis, serial cryosections were collected until the largest cross-sectional diameter of each construct was reached, corresponding to the center of the tissue. Three consecutive central sections were selected for analysis. In each section, the epidermis was divided into nine equal segments, generating ten evenly distributed measurement points across the entire epidermis (figure S1). Epidermal thickness was measured perpendicular to the basement membrane at each location using Fiji software. Thirty measurements (10 measurements per section × 3 sections) were averaged to obtain one biological replicate. Epidermal coverage was defined as the percentage of the tissue surface covered by a continuous epidermal layer. It was calculated by dividing the length of the continuous epidermis by the total tissue length and multiplying the result by 100.

#### 2.3.2. Evaluation of SN maturation

To investigate the effects of different medium compositions on sensory neuron maturation, SNs were first cultured in NMM for 3 days after seeding.

Subsequently, the culture medium was replaced with NMM/ALIM mixtures at different ratios of 100:0, 75:25, 50:50, 25:75, and 0:100, and SNs were cultured for an additional 10 days. At the end of the culture period, brightfield images were acquired for each condition. Axonal outgrowth was quantified using the NeuronJ plugin in Fiji. For each neurosphere, all visible axons extending from the neuronal cluster were manually traced, and the average axon length was calculated (figure S2). Three to four neurospheres were analyzed for each biological replicate, and their average axon length was used. Following image acquisition, total RNA was isolated from each group for quantitative real-time PCR analysis to evaluate the expression of sensory neuronal markers (SCN9A, TRPV1, and TUBB3).

### 2.4. Fabrication of the skin chip

The skin chip used to reconstruct the SN-incorporated HSE was adapted from our previously reported design [35]. The chip consisted of a PDMS base, a PDMS middle lid, and two poly (methyl methacrylate) (PMMA) side lids.

#### 2.4.1 Fabrication of the PDMS chip base

A negative mold was fabricated by milling a PMMA slab using a milling machine (SRM-20, Roland). PDMS monomer and curing agent were mixed at a ratio of 10:1 (w/w), thoroughly degassed under vacuum, poured into the PMMA mold, and cured at 80 °C for 2 h.

After curing, both the PDMS base and glass coverslips were sequentially cleaned with distilled water, 70% ethanol, and acetone. The cleaned surfaces were treated using oxygen plasma (Femto PCCE, Diener) at 0.5 mbar and 60 W for 1 min before immediately bonding the PDMS layer to the glass coverslip. The assembled chips and PDMS middle lids were subsequently post-cured and sterilized at 160 °C for 2 h.

#### 2.4.2 Fabrication of the chip lid

The chip lid consisted of one PDMS middle lid and two PMMA side lids. The PDMS middle lid was fabricated using the same procedure described for the PDMS chip base. The PMMA side lids and C-shaped connectors were manufactured by CNC milling from PMMA sheets. Following fabrication, the connector ends were polished to ensure a tight fit within the side lids.

PCL pillars were fabricated inside the PMMA side lids. Briefly, PCL pellets (average Mn 45,000 g mol⁻¹, Sigma-Aldrich) were heated to 155 °C for 1 h. The PMMA side lid was placed into a customized PDMS mold positioned on a height-adjustable stage. Molten PCL was dispensed through a syringe into the designated cavity until completely filled. The assembled mold was subsequently transferred to 4 °C for 1 min to solidify the PCL, producing PCL pillars firmly bonded to the PMMA side lids.

### 2.5. Construction of the SN-incorporated HSE

Prior to collagen casting, the PDMS base and middle lid were treated with oxygen plasma for 3 min to activate the surface. The activated PDMS was subsequently functionalized using an APTES/glutaraldehyde coating to improve collagen adhesion. Briefly, the devices were incubated in 5% (v/v) (3-aminopropyl)triethoxysilane (APTES, Sigma-Aldrich) solution for 30 min at RT, washed five times with distilled water, and dried at 110 °C for 10 min. The APTES-coated surfaces were then incubated with 2.5% (v/v) glutaraldehyde (Sigma-Aldrich) for 30 min at RT, followed by five washes with distilled water. Finally, the coated devices were incubated at 60 °C for 1 h immediately before collagen casting.

Following surface functionalization, the PDMS middle lid and PMMA side lids were assembled onto the PDMS base. A total of 590 μL of a mixed hydrogel consisting of neutralized collagen type I solution (4.0 mg mL⁻¹), 10% (v/v) Geltrex, and HDFs (1 × 10⁵ cells mL⁻¹) was prepared. The gel was injected into the chip chamber and allowed to crosslink at 37 °C for 30 min. Following gelation, DMEM supplemented with 10% (v/v) FBS was added. The PMMA side lids were then carefully removed, exposing two openings at both sides of the collagen construct for subsequent SN seeding. The constructs were washed three times with PBS and cultured in DMEM supplemented with 10% FBS. To enhance neuronal attachment, the collagen surface was coated with PDL and laminin one day before SN seeding.

For epidermal reconstruction, HEKs were suspended in CnT-NX-E medium supplemented with 2% Geltrex and seeded onto the upper surface of the collagen construct within the central culture chamber at a density of 1.8 × 10⁵ cells cm⁻². The epidermal layer was maintained under submerged conditions for 3 days to establish a confluent keratinocyte monolayer. For neuronal incorporation, four to five SNs were carefully seeded into each side opening adjacent to the preformed guidance channels. NMM was added to the side reservoirs to support neuronal survival and axonal extension, while HEKs were maintained independently in CnT-NX-E medium. Both cell types were cultured separately for 3 days.

After this initial culture period, all culture medium was removed, and the PDMS middle lid was carefully detached to expose the epidermal surface. A co-culture medium consisting of a 1:1 mixture of NMM and ALIM was added to the device, with the medium level maintained below the epidermal surface to establish ALI conditions. The SN-incorporated HSEs were cultured under ALI conditions for 10 days, with medium replacement every other day. At the experimental endpoint, the constructs were fixed with 4% PFA for 30 min at RT, washed twice with PBS, and stored in PBS until further use.

### 2.6. Histological characterization

Fixed samples were cryoprotected by sequential immersion in 10%, 20%, and 30% (w/v) sucrose solutions prepared in PBS until the samples sank. The samples were then embedded in optimal cutting temperature (OCT) compound, rapidly frozen in liquid nitrogen, and stored at −80 °C until sectioning. Cryosections (10 μm thick) were prepared using a cryostat (Leica) for H&E staining and immunofluorescence (IHC) staining.

For H&E staining, cryosections were stained with Mayer’s hematoxylin followed by 0.5% eosin Y in ethanol and imaged using a brightfield microscope (Nikon Eclipse Ti-E). For IHC staining, cryosections were rinsed with PBS for 10 min and permeabilized and blocked for 1 h at RT using blocking buffer containing 0.1% Triton X-100 and 5% donkey serum in PBS. Primary antibodies against CK14 (1:200, Abcam), involucrin (INV, 1:200, Invitrogen), filaggrin (FLG, 1:500, Invitrogen), and vimentin (VIM, 1:200, Invitrogen) were diluted in 1:10 diluted blocking buffer and incubated with the sections overnight at 4 °C. The following day, sections were washed with 1:10 diluted blocking buffer and incubated for 1 h at RT with the corresponding secondary antibodies (Alexa Fluor 488 donkey anti-rabbit, 1:500; Alexa Fluor 647 donkey anti-mouse, 1:500). After three washes with PBS, nuclei were counterstained with DAPI (0.2 μg mL⁻¹) for 10 min. Finally, the sections were mounted using fluorescence mounting medium (Dako, Agilent) and imaged using a fluorescence microscope (Nikon Eclipse Ti-E).

### 2.7. Microfluidics needle-free jet injection (NFJI) setup

Microjets were generated using a CW laser (wavelength 1950 nm) directed through an optical fiber onto the glass–liquid interface of a microfluidic chip. Laser exposure induced localized vapor bubble nucleation and expansion, which forced injectate out of the microfluidic chip (jetting chamber) through a micronozzle as a high-velocity jet. Pulse duration was fixed at 30 ms and controlled via an Arduino-based triggering system.

Jet velocity and volume were tuned by adjusting laser power and the liquid filling level of the chip; under the settings used here, jets had a tip velocity of about 29 to 35 m s^-1^ (mean velocity of 31.87 ± 2.89 m s⁻¹), a diameter of ∼100 µm (97.92 ± 13.4 μm), consistent with a previous version of this system [23,24]. Due to the high absorption coefficient of water at the laser wavelength (α = 110 cm^−1^ [36]) no dye is needed. Combined with the short cavitation times of our system, the liquid properties of the jet have been shown not to be affected by heating [23]. Microfluidic channels were fabricated from MEMPax Borofloat glass wafers (Schott), as described previously [23,24]. The injectate was introduced into the microfluidic chip immediately prior to each experiment using a TSP Standard FS Tubing of 150 μm Inner Diameter and 3623 μm Outer Diameter ((TSP 150375, TSP Standard FS Tubing; BGB Analytik, Germany) connected to a Hamilton 100 µL syringe (700 series, model 710; PN 80600, Hamilton Company, USA) via an in-house developed chip holder. The standoff distance between the chip nozzle and the target surface was 2 mm to allow for visualization of the injection events, and close enough to reduce jet break-up before impact.

Jet formation and impact were imaged with a high-speed camera (Photron FASTCAM SA-X2) fitted with a Navitar 12× Ultra Zoom lens. Backlight illumination was used as the primary imaging modality for jet front tracking, with frontal illumination used supplementarily to visualise the nozzle and chip geometry and for controlling the filling level. In this way, the absence of bubbles before the laser exposure to the liquid in the chamber was confirmed.

### 2.8. Characterization of jet dynamics and injection performance in gel substrate

Jet velocity was characterized by tracking the position of the jet front across consecutive high-speed image frames for the total number of frames. The displacement of the jet front between frames was divided by the inter-frame time interval to obtain velocity, and the mean velocity over the first 2 mm of jet travel was reported as the primary metric. Image analysis was performed using a custom MATLAB script developed for automated jet front detection and tracking. Experiments were conducted with optimized laser parameters for each injectate used in the study. High-speed images were acquired between 25,000 and 40,000 fps to characterize the resulting jet dynamics for PBS, RTX, 1% lidocaine hydrochloride, and 4% lidocaine hydrochloride.

Penetration depth and injected volume were characterized using transparent cuvettes filled with a mixed hydrogel consisting of neutralized collagen type I solution and Geltrex prepared as described in Section 2.5. Gels were kept immersed in PBS until the moment of injection to maintain hydration and reproduce conditions representative of the innervated chip environment. A calibration study was performed using high-speed imaging between the same fps range (25,000 - 40,000) while systematically varying the number of injections to establish the relationship between jet number, penetration depth, and cumulative delivered volume for each injectate as described in Section 2.13. To facilitate image post-processing, Allura Red (0.1% w/v) was added to the injectates to enhance cavity contrast and visualization. From previous studies, Allura red has negligible effect on air-liquid surface tension and acts as an optical absorber [37]. The primary study parameter was injection depth measured from the lower border of the hydrogel meniscus in the cuvette. Injections were repeated until either a penetration depth of at least 1600 μm was achieved following a single injection event or a plateau in cavity depth was observed after multiple injections, whichever occurred first.

### 2.9. Microfluidics NFJI into SN-incorporated HSEs

Based on the jetting parameter calibration and our preliminary pilot experiments, 30 repeated injections per site were selected for all injectates to provide a consistent and reproducible injection condition for the skin chip experiments. Thirty individual jets were delivered to each injection site, defined as the center of the epidermal region of the SN-incorporated HSE. Throughout the procedure, the HSEs were maintained in culture medium with the epidermal layer exposed to the air and handled under sterile conditions throughout. The experimental conditions were identical to the calibration studies performed, and the chip was positioned perpendicular to the microfluidic chip at the 2 mm stand-off distance from the microfluidic chip nozzle exit. To minimize stress on the cells and liquid evaporation induced by the high-intensity illumination required for high-speed imaging, the experiments were otherwise conducted under low-light conditions. A USB digital microscope cameras were used to acquire still images before, during, and after injection. Following injection, the SN-incorporated HSEs were further cultured for 24 h before fixation and preservation in PBS for subsequent immunostaining.

### 2.10. Needle injection and topical administration to SN-incorporated HSEs

For needle injection, a 30G needle was used to puncture the center of the epidermal region and extend to the bottom of the gel construct. Subsequently, 2 µL of PBS containing 10 µM RTX was pipetted into the wound. For topical administration, 2 µL of PBS containing 10 µM RTX was directly applied to the center of the epidermal surface without mechanical penetration. Following treatment, the SN-incorporated HSEs were maintained in culture for a further 24 h before fixation and preservation in PBS for subsequent immunostaining.

### 2.11. Immunofluorescence staining

Immunofluorescence staining was performed on fixed samples to visualize neuronal networks and skin tissue morphology. Briefly, samples were permeabilized with 1% Triton X-100 in PBS for 5 min and blocked overnight at 4 °C under gentle agitation using a blocking buffer consisting of 5% donkey serum, 3% bovine serum albumin (BSA), and 0.05% Tween-20 in PBS. Samples were subsequently incubated overnight at 4 °C under gentle agitation with primary antibodies against βIII-tubulin (1:500, Novus), BRN3A (1:500, Abcam), TRPV1 (1:500, Invitrogen), CGRP (1:500, Abcam), FLG (1:500, Invitrogen), and COX-2 (1:500, Invitrogen) diluted in blocking buffer. The following day, samples were washed three times with washing buffer (0.05% Tween-20 and 3% BSA in PBS) and incubated overnight at 4 °C under gentle agitation with the corresponding secondary antibodies (Alexa Fluor 488 donkey anti-rabbit, Alexa Fluor 488 donkey anti-mouse, Alexa Fluor 568 donkey anti-rabbit, Alexa Fluor 568 donkey anti-mouse, and Alexa Fluor 647 donkey anti-chicken; all 1:500). After three washes with PBS, cytoskeleton was stained with Alexa Fluor 568 phalloidin (1:500) for 1 h at RT, followed by DAPI staining for 20 min. Samples were stored in PBS until imaging and imaged using a confocal microscope (Nikon Eclipse Ti2 two-photon).

### 2.12. RNA extraction, reverse transcription, and quantitative RT-PCR

SNs cultured under different medium compositions for 10 days or exposed to RTX for 24 h in 2D culture were collected for gene expression analysis. Total RNA was extracted using the Maxwell® RSC simplyRNA Tissue Kit (Promega) according to the manufacturer’s instructions. Purified RNA was eluted in nuclease-free water, and RNA concentration and purity were determined using a NanoDrop system (Thermo Fisher Scientific). The RNA was then reverse-transcribed into cDNA with iScript cDNA Synthesis Kits (Bio-Rad) according to the manufacturer’s protocol. Quantitative RT-PCR was performed using iQ SYBR Green Supermix on the PCR machine (Bio-Rad). SCs cultured on the well plate were used as a control. Relative mRNA expression levels were analyzed by the ΔΔCT method and normalized to the housekeeping gene RPLP0. The primer sequences used in this study are listed in table S1.

### 2.13. Image analysis

A custom MATLAB (MathWorks, Natick, MA, USA) image-processing algorithm was developed to quantify cavity depth and volume as a function of time for each recorded jet injection event. The region of interest (ROI) was manually defined in a frame where the injection site was visible, around the hydrogel region in which jet penetration and subsequent cavity formation were visible in the high-speed recordings. Automated image-enhancement procedures were applied to standardize image contrast and illumination across recordings, followed by image binarization to identify the visible cavity region. The detected cavity profile was used to quantify cavity depth and projected area.

The transient cavity volume was estimated from the binarized high-speed image sequences assuming axial symmetry around the cavity centerline. For each frame, the cavity was divided into horizontal slices, and the volume was calculated using a disk-integration approach. The local radius of each slice was determined from the measured cavity width in the binary image, and the total apparent cavity volume was calculated by summing the volumes of the individual disks:

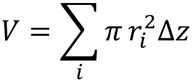

where *r_i_* is the local cavity radius and Δ*z* corresponds to the physical pixel size in the axial direction. This procedure provided the temporal evolution of cavity volume for each injection event.

Two characteristic volume metrics were extracted from each transient cavity volume profile. The maximum cavity volume (*V*_max_) was defined as the largest cavity volume measured during the recording. The stable cavity volume (*V*_stable_) was calculated as the mean cavity volume over the final five analyzed frames:

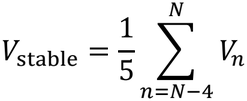

where *N* denotes the last analyzed frame and *V_n_* is the cavity volume at frame *n*. The maximum and stable cavity volumes obtained for each injection were subsequently plotted as a function of injection number using GraphPad Prism 11 (GraphPad Software, San Diego, CA, USA) to evaluate changes in cavity formation and fluid deposition with repeated injections (figure S3).

Importantly, the calculated cavity volume represents the apparent volume of the visible cavity generated within the hydrogel rather than a direct measurement of the actual volume of liquid delivered. Because the analysis is based on a 2D image projection and assumes axial symmetry, out-of-plane cavity deformation and anisotropic spreading within the hydrogel cannot be directly quantified. In addition, the measured cavity volume can be influenced by the diffusion and spreading behaviour of the injected formulation, as well as its physicochemical interactions with the hydrogel matrix. Differences in diffusion rate may therefore affect the size of the visible region identified during image binarization. Accordingly, the calculated volume was interpreted as an indicator of cavity formation, expansion–contraction dynamics, and fluid–hydrogel interactions, rather than an absolute measurement of retained injectate volume. From previous works measurements, a jet volume in of ∼10 nL is ejected with each pulse [38].

The accuracy of the image-processing algorithm was validated against manual measurements performed in PFV4 (Photron, Tokyo, Japan) using the final frame of three randomly selected videos. Both methods employed the same spatial calibration factor of 12.5 μm pixel⁻¹.

Injection efficiency was quantified as the ratio of effective injections to the total number of laser pulses delivered for each liquid in each cuvette. An average injection efficiency of 82.23% was achieved across all experimental conditions (figure S4). The contact angle of the substrates was also measured by depositing a controlled-volume water droplet (0.5 μL) using a micropipette. The advancing, receding, and static contact angles were recorded using a high-speed camera (Photron FASTCAM SA-X2) at a frame rate of 75 fps. The contact angle measurements indicated the skin chips are hydrophilic with an average static contact angle of 62.17°± 21.75° (figure S5).

For quantitative analysis of epidermal thickness in the SN-incorporated HSEs, constructs were cryosectioned and stained with H&E. Epidermal thickness was quantified using the same method described in Section 2.3.1. To quantitatively assess neuronal responses in SN-incorporated HSEs following treatment with different injectates and delivery routes, βIII-tubulin staining was used to visualize axonal outgrowth. The longest axon extending from each SN-seeding region was measured, and measurements from the two SN-seeding regions within each chip were averaged to obtain one biological replicate. The longest axon length was selected as a consistent morphological readout of each construct, as it represents the maximal extent of axonal outgrowth of the SNs to the tested stimuli.

### 2.14. Statistical analysis

The data presented in this study were shown as mean ± SD and were analyzed using GraphPad Prism 11 software. Each experiment was repeated at least three times using biologically independent samples. Statistical analysis was performed using unpaired t-test, and one-way ANOVA with Tukey’s or Dunnett’s multiple comparisons post-hoc test (∗p < 0.05, ∗∗p < 0.01, ∗∗∗p < 0.001).

## 3. Results and discussion

### 3.1. Generation of human iPSCs-derived sensory neurospheres

Human iPSCs were differentiated into SNs following a previously reported protocol [33,34], as illustrated in figure 1(a). During the 10-day differentiation process, the neural clusters progressively increased in size and formed uniform, compact, and spherical neurospheres within the agarose microwells. At the end of the differentiation process, the SNs had an average diameter of 364.17 ±

**Figure 1.**
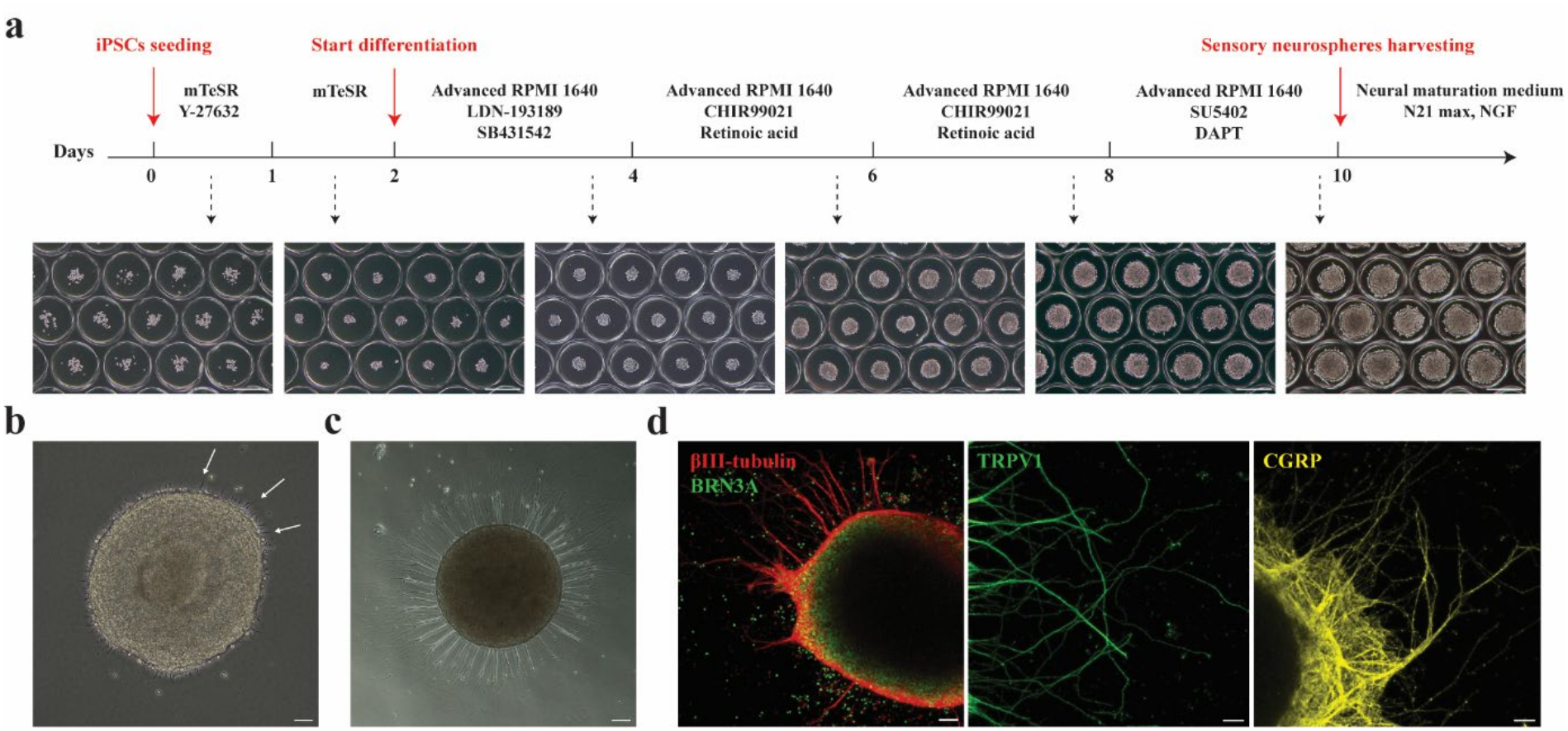
Differentiation process of iPSCs into SNs. (a) Schematic timeline of the differentiation protocol used to generate human iPSCs-derived SNs, together with representative brightfield images of agarose microwells showing neural cluster formation at different differentiation stages. (b) Representative brightfield image of SNs cultured in NMM for 1 day after seeding into a well plate, showing axonal outgrowth from the neurosphere periphery (white arrow). (c) Representative brightfield image of SNs cultured in NMM for 10 days, demonstrating extensive axonal extension. (d) Immunofluorescence staining of SNs after 10 days of culture in NMM, showing the sensory neuronal markers BRN3A (green), TRPV1 (green), and CGRP (yellow), with βIII-tubulin (red) labeling neuronal cell bodies and axons. Scale bars are 400 µm (a), 100 µm (b, c), and 50 µm (d).

32.83 µm. Following differentiation, the SNs were collected from the agarose microwells and transferred to the well plates, where they were cultured in NMM to promote neuronal maturation and axonal outgrowth. As shown in figure 1(b), the SNs had begun to extend axons from their periphery on the first day of NMM culture. Continued culture in NMM led to an extensive and radially oriented axonal outgrowth from the SNs after 10 days (figure 1(c)).

The sensory neuronal phenotype of the differentiated SNs was further characterized by immunofluorescence staining (figure 1(d)). The nociceptive ion channel transient receptor potential vanilloid 1 (TRPV1), which is associated with nociceptive sensory neurons and responds to stimuli including capsaicin and heat [39,40], was detected within the SNs. Calcitonin gene-related peptide (CGRP), a characteristic marker of peptidergic primary sensory neurons [41], was also expressed. BRN3A, a transcription factor expressed in sensory neurons [42], was detected in neuronal nuclei, while βIII-tubulin was used to visualize neuronal cell bodies and axons. Together, the expression of sensory neuronal markers and the extensive axonal outgrowth confirmed the successful generation and maturation of iPSC-derived SNs with a nociceptive neuronal phenotype.

### 3.2. Identification of a Compatible Co-culture Medium

A compatible co-culture medium was required to support both epidermal differentiation and SN maturation during reconstruction of the SN-incorporated HSEs. Therefore, different ratios of NMM and ALIM were evaluated using separate skin and neuronal culture models. Epidermal differentiation was assessed by epidermal thickness and coverage, while SN maturation was evaluated based on axonal outgrowth and the expression of neuronal and sensory neuron-associated genes. Representative images and the quantitative analysis procedures are shown in figure S1 and S2.

To evaluate the effect of medium composition on epidermal development, skin constructs were established using a transwell model. Following 3 days of submerged HEK culture, the constructs were maintained under ALI conditions for an additional 10 days using different NMM ratios. As shown in figure 2(a)– (c), increasing the proportion of ALIM generally improved epidermal formation. The 0:100 (NMM : ALIM) group exhibited the greatest epidermal thickness (23.11 ± 1.89 µm), whereas the 50:50 group showed a significantly lower thickness (16.83 ± 3.60 µm). Further increasing the NMM proportion resulted in a more pronounced reduction in epidermal thickness, with values of 10.94 ± 1.44 µm and 9.56 ± 0.93 µm for the 25:75 and 100:0 groups, respectively. A similar trend was observed for epidermal coverage. The 50:50, 25:75, and 0:100 (NMM : ALIM) groups exhibited continuous epidermal coverage, whereas the 100:0 and 75:25 groups showed substantially reduced coverage of 66.34 ± 2.53% and 64.45 ± 3.79%, respectively. These results indicate that increasing the proportion of NMM compromised epidermal development, particularly in the 100:0 and 75:25 groups. Although the 50:50 group exhibited a thinner epidermis than the 25:75 and 0:100 groups, it maintained continuous epidermal coverage.

**Figure 2.**
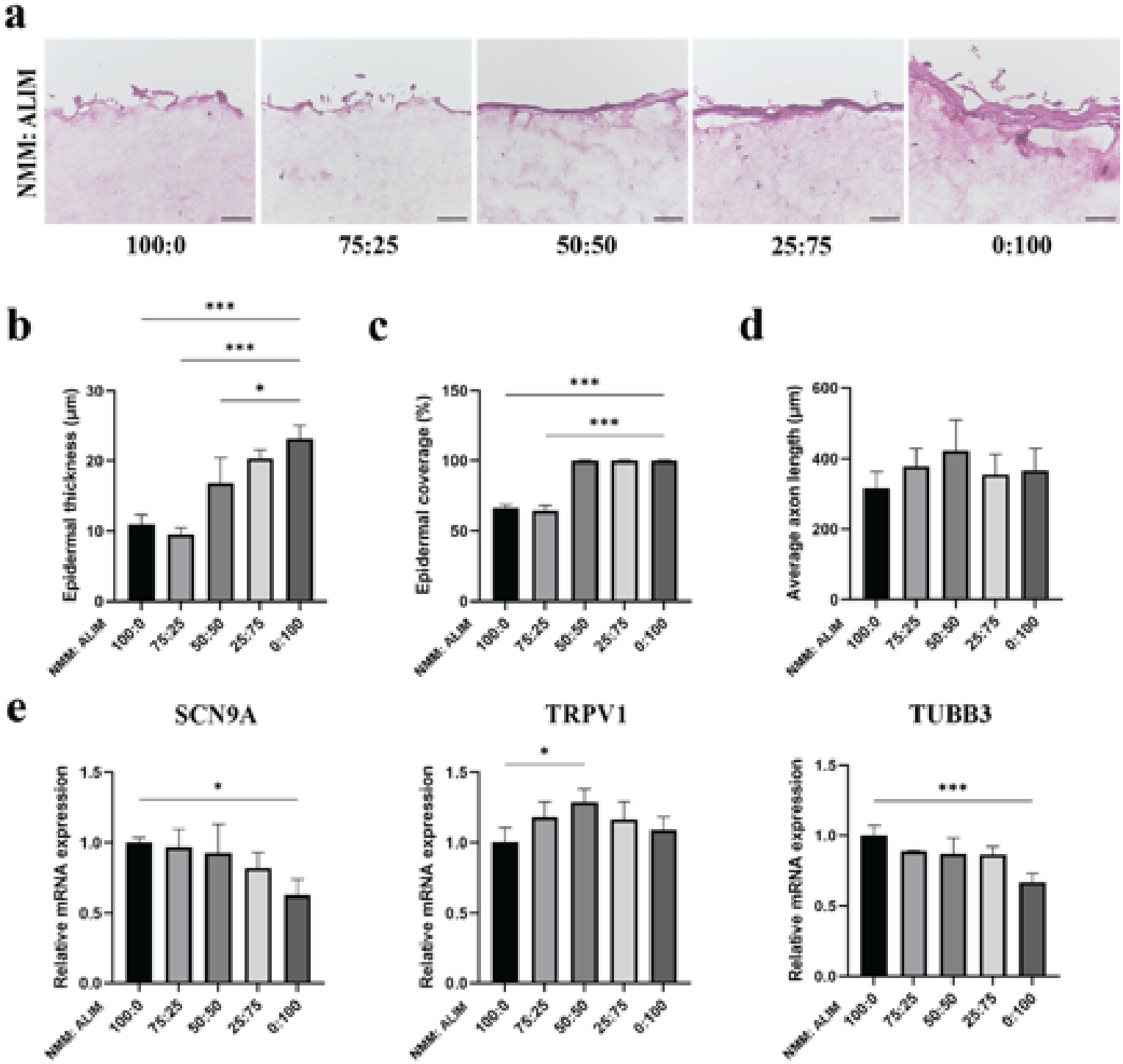
Optimization of the co-culture medium to support SNs maturation and epidermal differentiation. (a) Representative H&E staining of skin constructs cultured under ALI conditions in the transwell model using different ratios of NMM and ALIM. Quantitative analysis of (b) epidermal thickness and (c) epidermal coverage was performed for each group. (d) Quantification of the average axon length of SNs cultured in NMM for 3 days, followed by 10 days of culture in different NMM/ALIM ratios. (e) Relative mRNA expression of SCN9A, TRPV1, and TUBB3 in SNs after 10 days of culture in different medium compositions. Scale bars are 50 µm (a). ∗p < 0.05, ∗∗p < 0.01, ∗∗∗p < 0.001, one-way ANOVA with Tukey’s multiple comparisons post-hoc test, n = 3.

The effect of the different medium compositions on SNs was subsequently evaluated in 2D culture. Following 3 days of culture in NMM, SNs were exposed to the different NMM ratios for an additional 10 days. Axonal outgrowth was quantified by measuring the average axon length extending from individual SNs (figure 2(d)). The 50:50 group exhibited the greatest average axon length (422.56 ± 87.45 µm). However, no statistically significant differences were observed between the groups. The comparable axonal outgrowth across the tested conditions indicated that partial replacement of NMM with ALIM did not substantially impair axonal extension. To further assess the influence of medium composition on the neuronal phenotype, the expression of SCN9A, TRPV1, and TUBB3 was analyzed (figure 2(e)). SCN9A encodes the voltage-gated sodium channel Nav1.7, which is highly associated with peripheral sensory neurons and plays an important role in triggering action potentials that allow the nervous system to detect pain and smell [43,44].

TRPV1 encodes a nociceptive ion channel involved in the detection of noxious thermal and chemical stimuli, and is widely used as a marker of nociceptive sensory neurons [39]. TUBB3 encodes βIII-tubulin, a neuronal cytoskeletal protein that builds and organizes microtubules, enabling proper axonal growth and been recognized as a classic neuronal marker [45]. Compared with the pure NMM group, the pure ALIM group showed significantly reduced SCN9A and TUBB3 expression, suggesting that complete replacement of the NMM may compromise the neuronal phenotype. In contrast, the 50:50 group exhibited significantly increased TRPV1 expression compared with the pure NMM control, while maintaining comparable axonal outgrowth.

Taken together, the medium composition substantially influenced epidermal formation while having a more limited effect on axonal outgrowth. Although the 50:50 (NMM : ALIM) condition resulted in a thinner epidermis than the pure ALIM conditions, it maintained continuous epidermal coverage and supported robust axonal outgrowth and sensory neuron-associated gene expression.

Therefore, the 50:50 (NMM : ALIM) composition was selected as the co-culture medium for subsequent reconstruction of the SN-incorporated HSEs.

### 3.3. Establishment and characterization of SN-incorporated HSEs

To reconstruct the SN-incorporated HSE, a previously developed PDMS-based skin chip designed for vascularized HSE culture was adapted to incorporate a neuronal component [35]. As shown in figure 3, the device consisted of a PDMS base and middle lid that enabled a raised central gel region for epidermal reconstruction. The elevated gel surface was used for HEK seeding and enabled the establishment of ALI conditions during subsequent culture.

**Figure 3.**
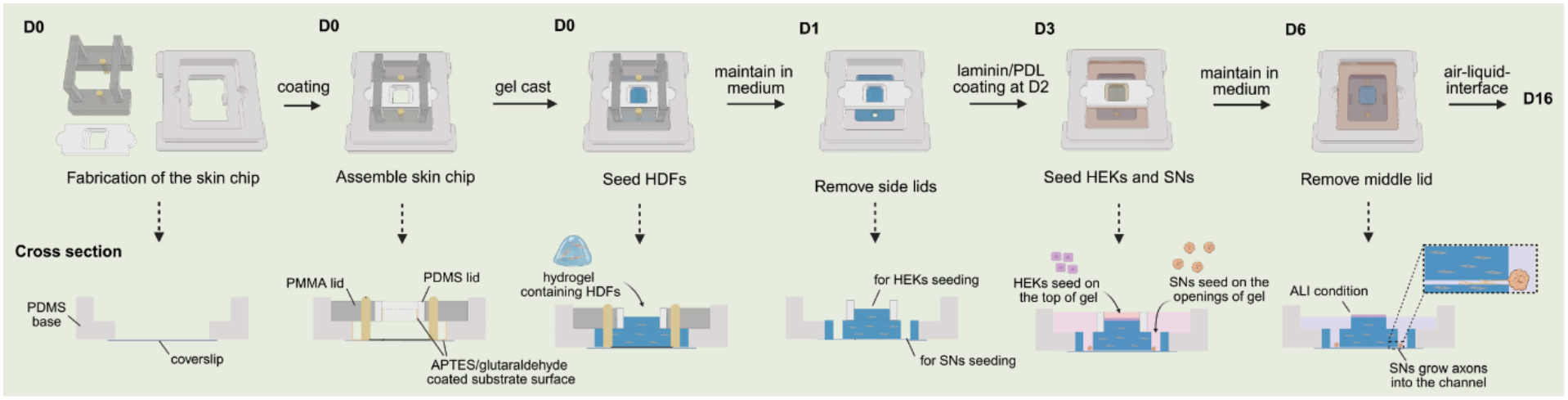
Fabrication of SN-incorporated HSEs. Schematic illustration of the fabrication process for reconstructing the SN-incorporated HSEs. (Created with BioRender.com).

After seeding HEKs and SNs into their respective regions, the two cell populations were initially maintained separately for 3 days before switching to the optimized 50:50 co-culture medium for a further 10 days. Establishing neuronal outgrowth within a 3D extracellular matrix (ECM) environment is important for reconstructing the complex neural architecture of HSEs. Previous studies have used different hydrogel systems, including collagen, fibrin, and gelatin methacryloyl (GelMA), for 3D neuronal culture, while the biochemical composition of the matrix can strongly influence neurite growth and extension [34,46,47]. In particular, the presence of laminin-rich ECM components has been associated with enhanced neurite spreading and elongation [48,49]. To further confirm its suitability for the SNs used here, we compared 4.0 mg mL⁻¹ collagen alone, collagen supplemented with 10% Geltrex, and Geltrex alone (figure S6). SNs cultured on collagen alone exhibited limited axonal extension, with an average axon length of 22.77 ± 50.92 µm. In contrast, the mixed gel of collagen with 10% Geltrex substantially enhanced axonal outgrowth, resulting in longer and more numerous axons with an average length of 215.64 ± 103.88 µm. SNs cultured directly on Geltrex showed a comparable level of axonal extension, with an average axon length of 189.11 ± 27.04 µm. These results demonstrate that incorporation of Geltrex substantially improved the ability of the collagen matrix for SN axonal outgrowth. Geltrex is a basement membrane extract enriched in ECM components, including laminin and collagen IV, which may provide biochemical cues supporting neuronal attachment and neurite extension [50–52]. The addition of 10% Geltrex into the collagen gel composition was therefore selected for subsequent reconstruction of the SN-incorporated HSE.

The reconstructed HSEs were subsequently characterized by histological examination. H&E staining demonstrated the formation of a continuous epidermal layer on the raised gel region (figure 4(a)). IHC staining further confirmed epidermal differentiation, with expression of the basal keratinocyte marker CK14 and the differentiation markers FLG and INV (figure 4(b)). FLG expression was mainly detected above the CK14 signals, consistent with the spatial organization of epidermal differentiation in native human skin [35]. VIM staining demonstrated the presence and distribution of HDFs throughout the dermal compartment. Notably, the epidermal layer in the reconstructed HSEs reached a thickness of 25.99 ± 6.38 µm, which was greater than that observed in the transwell model cultured under the same optimized 50:50 medium conditions (16.83 ± 3.60 µm). Although the epidermis in the HSEs was thinner than the approximately 40 µm thickness reported for previously described HSE models [53,54], it was within a comparable range and demonstrated improved epidermal development compared with the transwell model. These findings demonstrate that the optimized co-culture conditions supported epidermal formation and differentiation in the presence of the incorporated SNs.

**Figure 4.**
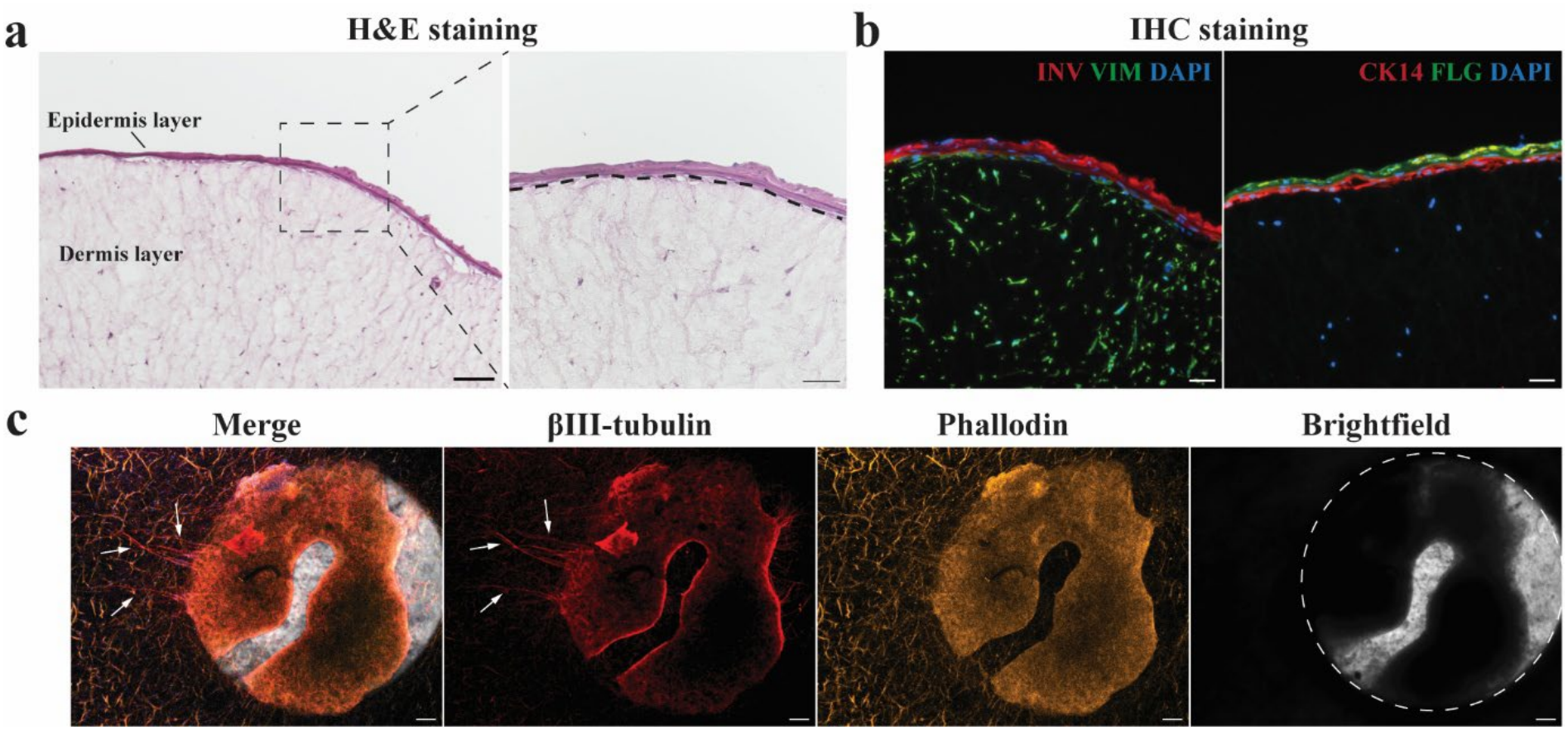
Histological characterization and neuronal integration of the SN-incorporated HSEs. (a) Representative H&E-stained sections showing epidermal formation within the SN-incorporated HSEs. The boxed region is enlarged to highlight the epidermal architecture, and the dashed line indicates the epidermis–dermis interface. (b) Immunofluorescence staining of HEKs differentiation markers showing FLG (green), CK14 (red), and INV (red). HDFs within the dermal layer were identified by VIM (green). Nuclei were stained with DAPI (blue). (c) Representative immunofluorescence images of the chips. Neuronal axons were labeled with βIII-tubulin, while F-actin was stained with phalloidin to visualize cell morphology. Brightfield images show the openings used for SN seeding. White arrows indicate axons extending, and dashed circles outline the SN seeding openings. Scale bars are 100 µm (a, overview), 50 µm (a, enlarged images; b), and 200 µm (c).

Finally, neuronal outgrowth within the reconstructed HSE was evaluated (figure 4(c)). Topographical cues, including fiber orientation and diameter, have been shown to influence neurite outgrowth and neural cell migration [55]. In particular, highly aligned microfibrous scaffolds can promote directional neurite extension and alignment, in contrast to the radial and relatively disorganized outgrowth observed on coverslips [34]. In HSEs, the fused SNs remained capable of extending axons from their periphery. Axons extended from the fused SNs, crossed the boundary of the opening region of the chip. Phalloidin staining additionally revealed elongated and branched HDF morphology surrounding the SNs and throughout the dermal matrix.

Collectively, these results demonstrate the successful reconstruction of SN-incorporated HSEs combining a differentiated epidermal layer, a fibroblast-containing dermal matrix, and sensory axonal outgrowth.

### 3.4. Characterization of NFJI and injectate delivery

To explore the application of the SN-incorporated HSE with NFJI, we first characterized the jetting and delivery behaviour of different injectates in a hydrogel model representative of the HSE dermal matrix. A solution of 0.1% Allura Red in PBS was initially used as a visual tracer to assess jet penetration into the hydrogel. The NFJI system was operated inside a fume hood, and a hydrogel with the same composition as that used for the HSEs was cast into cuvettes to characterize jet velocity, penetration depth, and estimated delivered volume (figure 5).

**Figure 5.**
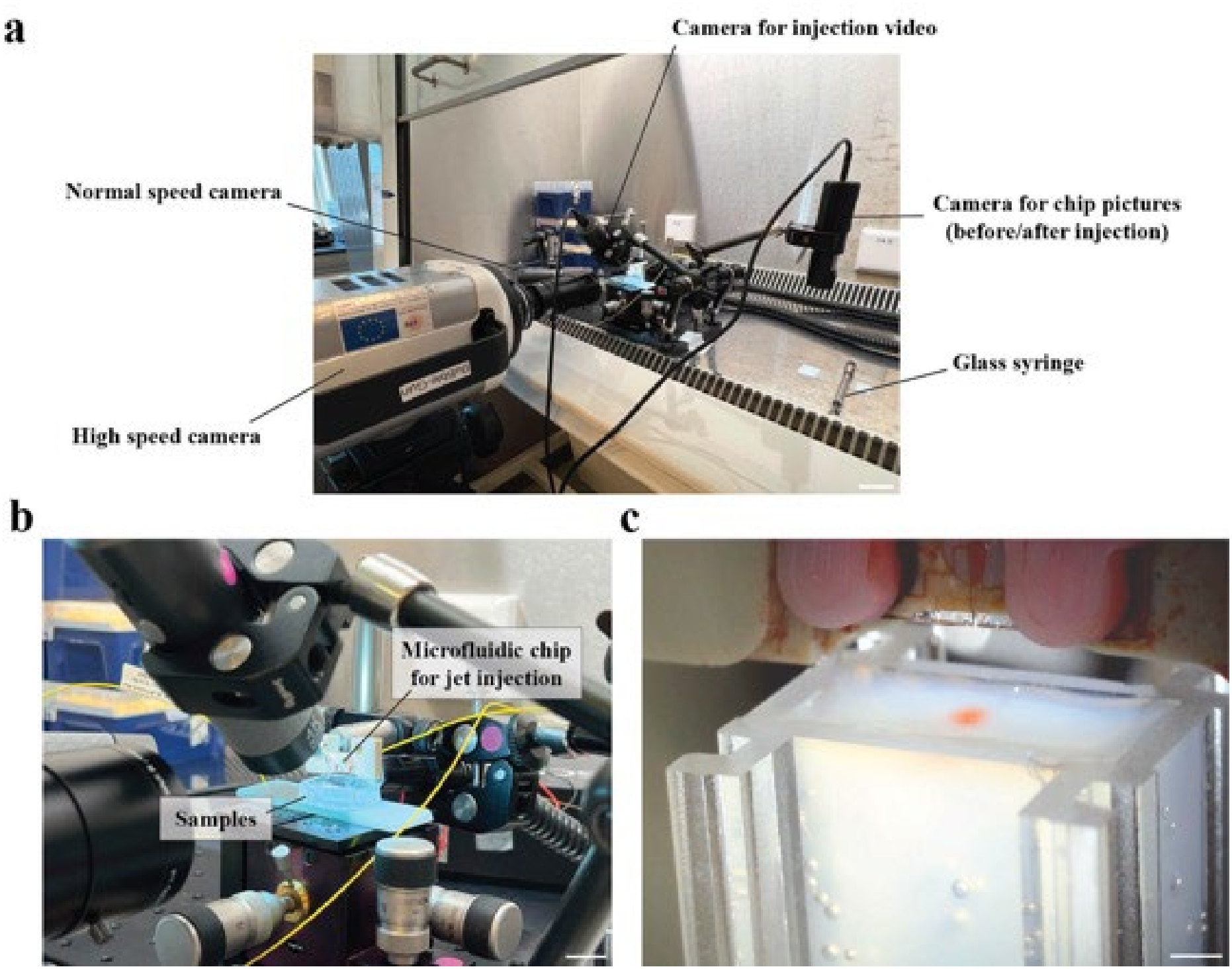
Equipment setup of the NFJI. (a) Overview of the NFJI system. (b) Detailed view of the injection platform with a skin chip positioned for NFJI. (c) Representative jet injection of 0.1% Allura Red in PBS into the gel cast in a cuvette for characterization of jet parameters. Scale bars are 75 mm (a), 25 cm (b), and 1 cm (c).

Figure 6 summarizes the jet velocity, penetration behaviour, and cumulative delivery performance of laser-induced microjets generated using PBS, RTX, 1% lidocaine hydrochloride, and 4% lidocaine hydrochloride. The mean jet velocities were approximately 29–35 m s⁻¹ across all four injectates (figure 6(a)). Although RTX showed the highest mean velocity, the differences between formulations were small relative to the experimental variability. The limited variation in jet velocity suggests that the differences in liquid properties (viscosity, density, and surface tension) among the tested formulations had little influence on the jet-generation stage under the present operating conditions. Previous studies have shown that the initial velocity of laser-induced microjets is primarily determined by factors including deposited laser energy, injector geometry, bubble dynamics, and meniscus configuration [29,56,57]. Nevertheless, liquid properties, such as increased viscosity, reduce jet velocity and final injection depth [25,58]. Thus, although the tested formulations produced similar initial jet velocities, differences in their interaction with the hydrogel substrate may still affect penetration and delivery.

**Figure 6.**
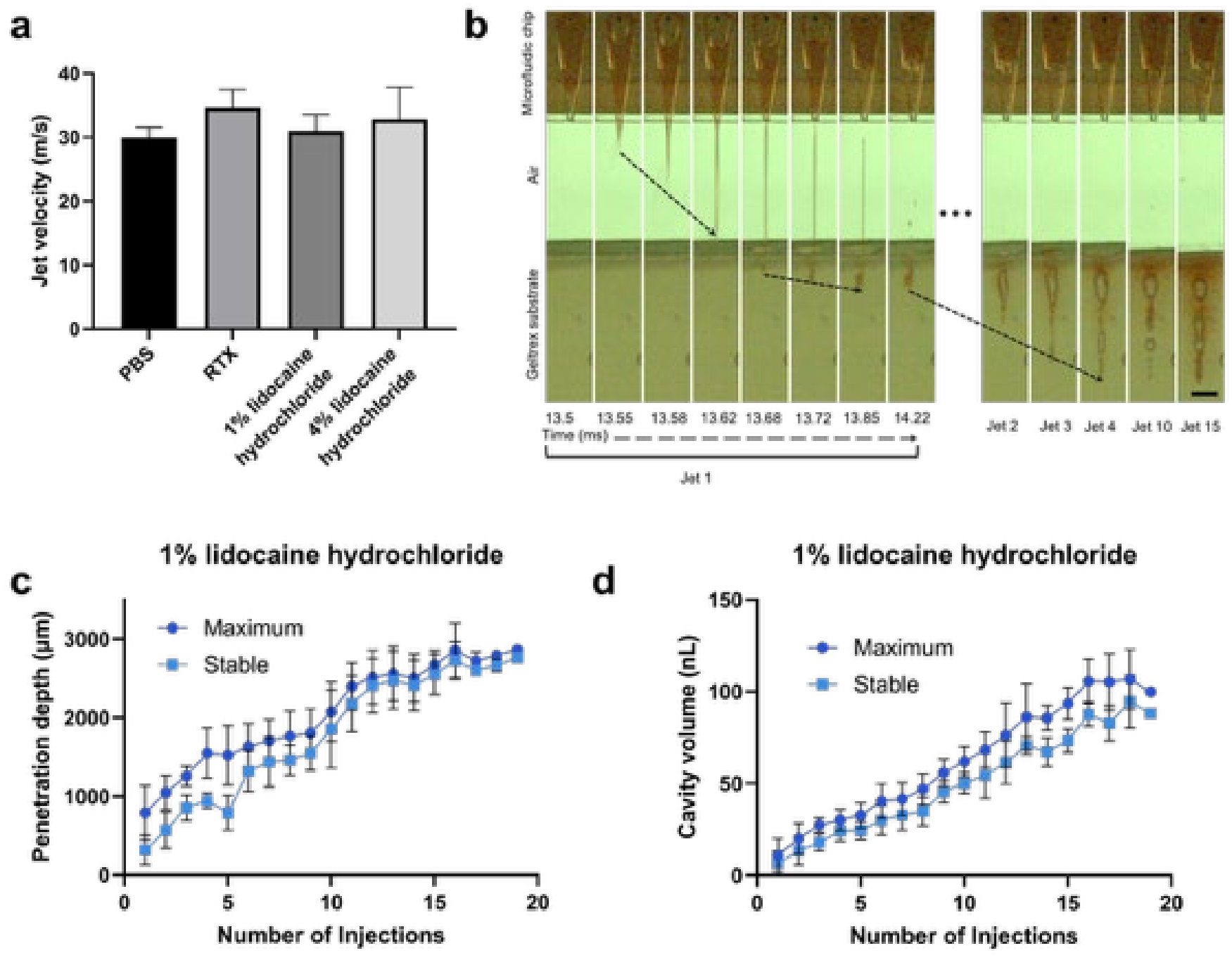
Characterization of laser-induced NFJI in hydrogel substrates. (a) Average jet velocity measured for PBS, RTX, 1% lidocaine hydrochloride, and 4% lidocaine hydrochloride. (b) Representative high-speed image sequence showing the penetration of successive microjets into the hydrogel substrate, illustrating jet formation, penetration across the air gap, and formation of injection tracks within the substrate. (c) Maximum and stable penetration depth as a function of the number of repeated injections for 1% lidocaine hydrochloride. Maximum and stable penetration depths are indicated by circles and squares, respectively. (d) Maximum and stable cavity volume as a function of the number of repeated injections for 1% lidocaine hydrochloride. Maximum and stable cavity volumes are indicated by circles and squares, respectively. Cavity volume was estimated from the visible cavity in the imaging plane and does not represent the actual volume of liquid delivered into the hydrogel. One-way ANOVA with Tukey’s multiple comparisons post-hoc test, n = 3. Scale bar is 500 µm (b).

Representative high-speed image sequences of repeated injections are shown in figure 6(b). Successive microjets generated distinct penetration tracks within the hydrogel, demonstrating consistent jet formation and delivery over repeated laser pulses. Repeated injections progressively enlarged the delivery pathway, indicating cumulative deposition of liquid within the substrate. Despite minor variations between individual injection events, all tested conditions achieved penetration depths of up to approximately 3 mm within 1–26 repeated injections at the same location (figure 6(c) and figure S7), with an average delivery efficiency of 82.23% (figure S4).

To further characterize cumulative delivery, penetration depth and injected volume (estimated by cavity volume) were quantified as a function of the number of injections using 1% lidocaine hydrochloride as a representative formulation (figure 6(c, d)). Penetration depth increased progressively with the number of injections, reaching approximately 2.8–3.0 mm after 15–20 injections (figure 6(c)). The maximum penetration depth was consistently greater than the stable penetration depth, although the difference between these measurements decreased as the number of injections increased. This suggests that repeated injections progressively establish a penetration pathway within the hydrogel, thereby reducing variation in penetration after multiple injections. Simultaneously, a jet arriving to the pathway will face increased resistance due to the liquid deposited in previous jetting events.

This behaviour is consistent with previous studies of repetitive needle-free microjet delivery, in which the first jet must penetrate the intact substrate whereas subsequent jets encounter a pre-existing pathway and therefore experience lower mechanical resistance. As a result, penetration depth initially increases with the number of injections before approaching a limiting depth determined by the mechanical response of the substrate. Once this depth is reached, additional injections are expected to contribute primarily to liquid deposition within and around the established pathway rather than substantially increasing penetration depth [29,58,59]. The present results showed a similar trend, with the maximum and stable penetration depths progressively converging as the number of injections increased. The mechanical properties of the hydrogel may also contribute to this behavior, and the addition of the liquid jets may induce local changes. Geltrex is a basement membrane extract matrix with relatively low stiffness and pronounced viscoelastic behavior [60], and its inclusion in the present collagen-based matrix may facilitate local deformation and pathway formation during the initial injections. However, with repeated jet impact, the increasing resistance of the surrounding matrix may progressively limit further penetration, resulting in a relatively stable cavity depth [29]. Therefore, the penetration depths observed here should be considered specific to the hydrogel composition, gelation conditions, temperature, and batch used in this study, as the mechanical properties of Geltrex are known to depend on its formulation and preparation conditions.

A similar increase was observed for the cavity volume (figure 6(d)). Both the maximum and stable cavity volumes increased with the number of repeated injections, approaching approximately 100 nL after 20 injections. The stable cavity volume remained slightly lower than the maximum value throughout the experiment, which may reflect relaxation of the hydrogel matrix, redistribution of liquid within the penetration cavity, or the disappearance of transient cavity regions during the measurement period. The overall increase in cavity volume with increasing injection number indicates that repeated microjets progressively enlarged the visible penetration cavity and increased the amount of liquid-associated space within the hydrogel. It is important to note that the measured apparent cavity volume does not represent the actual volume of liquid delivered into the hydrogel. The volume was estimated from the visible cavity in the imaging plane based on a 2D image analysis and an assumption of axial symmetry. Therefore, the measured value reflects not only the injection event but also subsequent cavity dynamics and interactions between the injected liquid and the hydrogel matrix. In particular, differences in liquid transport and diffusion within the hydrogel matrix may influence the size and shape of the visible cavity. Formulations with stronger interactions with the hydrogel or lower diffusion rates may therefore produce smaller apparent cavity volumes even when the actual injected volumes are similar [38]. The cavity volume should consequently be interpreted as a combined measure of injection-induced cavity formation and subsequent liquid–hydrogel interactions rather than as a direct measurement of the injected liquid volume.

The progressive increase in cavity volume with repeated injections can be explained by the formation of a preferential penetration pathway. As described above, subsequent microjets can preferentially follow previously generated pathways, thereby enlarging the existing cavity and increasing the volume of liquid-associated space rather than continuously extending the penetration depth [29,58,59,61]. Thus, once a relatively stable penetration depth has been reached, additional injections primarily contribute to cavity expansion and liquid deposition within the established pathway. This behaviour indicates that repeated injections can be used to progressively increase liquid delivery while maintaining a similar penetration depth, providing a practical basis for selecting the number of injections for subsequent skin chip experiments

The temporal scale of the volume measurements should also be considered when interpreting these data. The maximum and stable cavity volumes for individual injection events were determined within less than 0.01 s after jet impact, during which diffusion within the hydrogel is expected to have a limited influence. In contrast, the cumulative cavity volume was determined over the complete injection protocol, which lasted approximately 15–20 min. During this longer period, diffusion, cavity relaxation, and redistribution of the injected liquid may have contributed to the measured volume. In addition, because the analysis was based on a single 2D imaging plane, out-of-plane deformation or anisotropic cavity structures could not be quantified, representing a limitation of the current volume estimation approach.

Overall, these results demonstrate comparable jet-generation behavior across the tested liquid formulations under the present operating conditions. The calibration experiments further showed that the number of repeated injections provides a controllable experimental parameter for progressively increasing liquid-associated cavity volume, whereas the final penetration depth and cavity morphology are influenced by the properties of both the injected formulation and the target substrate. This consideration is particularly relevant for engineered skin models, where differences in matrix composition and mechanical properties may affect jet penetration, cavity formation, and liquid transport.

Based on the characterization of jet–hydrogel interactions, 30 repeated injections were subsequently performed at a single location on the SN-incorporated HSEs using each test formulation (PBS, RTX, 1% lidocaine hydrochloride, and 4% lidocaine hydrochloride) without the addition of 0.1% Allura Red. These injection conditions were selected to achieve penetration into the deeper region of the skin construct while maintaining the same jetting parameters characterized in the hydrogel calibration experiments. The resulting neural and tissue responses were then evaluated to assess the biological effects of the different injectates delivered by NFJI.

### 3.5. Evaluation of NFJI-induced responses in the SN-incorporated HSE

To evaluate whether the SN-incorporated HSE could reproduce neuronal responses to an injectable neurotoxic stimulus, RTX was selected as a positive control. RTX is a potent TRPV1 agonist that induces sensory neuronal damage and has been widely used as a positive stimulus for evaluating nociceptor responses [34]. Before applying RTX to the HSE, its effect on SNs was first confirmed in a 2D culture model. SNs were exposed to 10 µM RTX for 24 h, and neuronal morphology and gene expression were subsequently evaluated.

Before treatment, SNs displayed radial and elongated neurite outgrowth from the spheroid periphery. Following RTX exposure, pronounced neurite retraction was observed, while the overall spheroid morphology remained relatively intact (figure S8(a)). Consistent with these morphological changes, the expression of SCN9A, TRPV1, and TUBB3 was significantly reduced following RTX treatment, decreasing to 0.70-, 0.27-, and 0.21-fold of the untreated control, respectively (figure S8(b)). In contrast, the expression of genes ATF3 and GAP43 was significantly upregulated by 7.10- and 5.51-fold, respectively.

ATF3 is a stress-responsive transcription factor that is rapidly induced following neuronal stress and axonal injury [62], while GAP43 is associated with axonal growth, regeneration, and neuronal plasticity [63]. The simultaneous reduction in neuronal and nociceptor-associated markers and induction of stress- and regeneration-associated genes, together with the observed neurite retraction, indicated that RTX exposure induced a pronounced neuronal injury response in the SNs, as we hypothesized.

We next investigated whether the SN-incorporated HSE could reproduce this response following delivery of RTX to the epidermal surface. To distinguish the effect of the delivery method from the biological effect of RTX itself, three administration routes were compared: NFJI, conventional needle injection, and topical administration (figure 7(a)).

**Figure 7.**
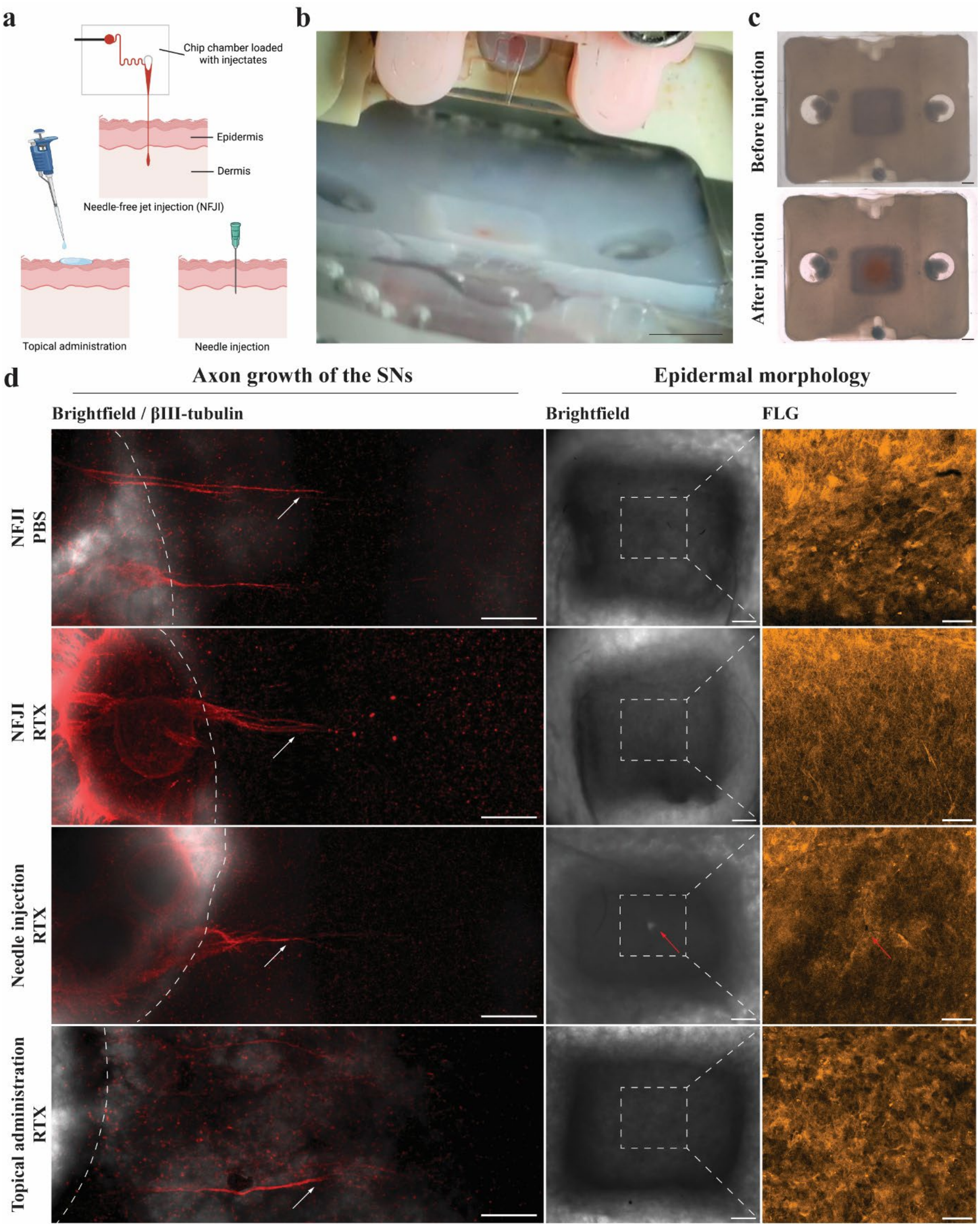
Effects of RTX administration on neuronal and epidermal responses in the SN-incorporated HSE. (a) Schematic illustration of the three RTX administration routes evaluated in the SN-incorporated HSE: NFJI, needle injection, and topical administration. (Created with BioRender.com) (b) Representative image of the NFJI of 0.1% Allura Red in PBS into the skin chip. (c) Representative images of the skin chip before and after NFJI with 0.1% Allura Red in PBS. (d) Representative images showing axonal outgrowth and epidermal morphology following RTX treatment. Neuronal axons were labeled with βIII-tubulin, and FLG was used to assess epidermal morphology. Brightfield images show the epidermal surface formed on the gel. White arrows indicate the longest axons extending. Dashed boxes indicate regions enlarged for FLG staining to visualize the epidermal morphology. Red arrows indicate the epidermal wound observed following needle injection. Scale bars are 2 mm (b), 1 mm (c), 200 µm (d, βIII-tubulin and FLG), and 500 µm (d, brightfield).

For NFJI, the injection parameters established using the cuvette model were applied to the HSEs. Successful delivery into the HSE was first visualized using 0.1% Allura Red in PBS, as shown in figure 7(b). The jet was injected onto the central raised epidermal surface, and the injectate was visibly delivered into the underlying hydrogel. Comparison of the chip before and after injection demonstrated diffusion of the injectate within the dermal matrix, extending from the epidermal region toward the surrounding area (figure 7(c)). The biological response to NFJI-delivered RTX was subsequently assessed by evaluating both axonal outgrowth and epidermal morphology (figure 7(d)). Following 24 h of culture after injection, the PBS control group showed the longest axon length of 1143.60 ± 195.80 µm. In contrast, jet injection of RTX resulted in a significant reduction in the longest axon length to 477.45 ± 142.26 µm (table 1), demonstrating that RTX delivered by NFJI induced pronounced axonal retraction within the skin chip. Despite this neuronal response, FLG staining revealed no obvious disruption of the epidermal structure following either PBS or RTX jet injection.

**Table 1.** Quantification of the longest axon length in SN-incorporated HSEs following different treatment conditions. Data are presented as mean ± SD. Statistical comparisons were performed against the NFJI with PBS group. ∗∗∗p < 0.001, one-way ANOVA with Dunnett’s multiple comparisons post-hoc test, n = 3.

| Conditions | Injectates | Longest axon length (µm) |
|---|---|---|
| NFJI | PBS | 1143.60 ± 195.80 |
| NFJI | RTX | 477.45 ± 142.26<sup>***</sup> |
| Needle injection | RTX | 424.17 ± 147.10<sup>***</sup> |
| Topical administration | RTX | 1098.13 ± 227.87 |
| NFJI | 1% lidocaine hydrochloride | 1115.53 ± 77.51 |
| NFJI | 4% lidocaine hydrochloride | 808.14 ± 31.55 |

To further evaluate the effect of the administration route, RTX was subsequently delivered by conventional needle injection and topical administration. For needle injection, a 30 G needle was inserted through the HSE from the center of the epidermal layer, followed by pipetting RTX solution into the resulting wound. RTX treatment resulted in a reduction of the longest axon length of 424.17 ± 147.10 µm. However, needle administration also produced an obvious localized wound within the epidermal layer, demonstrating the tissue disruption associated with direct needle penetration. In contrast, topical administration of RTX resulted in a longest axon length of 1098.13 ± 227.87 µm, comparable to the PBS jet-injection control, and no obvious disruption of epidermal morphology was observed. The effect of the different administration routes on the dermal fibroblast response was additionally evaluated by COX2 immunofluorescence staining (figure S9). ROIs were selected within the central dermal region beneath the epidermis and near the bottom of the hydrogel matrix. COX2-positive HDFs were detected in all treatment groups. However, no apparent differences in fluorescence intensity were observed between the groups.

Together, comparison of the three administration routes demonstrated distinct relationships between delivery method, neuronal response, and epidermal integrity. NFJI successfully delivered RTX into the HSE and induced substantial axonal retraction while preserving the overall epidermal structure. In contrast, conventional needle injection produced a comparable neuronal response but was accompanied by an apparent epidermal wound, whereas topical RTX administration did not induce a comparable axonal response. These findings demonstrate the potential of NFJI to deliver an injectable compound into the deeper regions of the HSE while minimizing direct mechanical disruption of the epidermal barrier. A limitation of NFJI is the control of delivered volume and penetration depth, which can be influenced by the injection parameters and tissue properties [23,25]. In the present study, the jet injection of RTX delivered approximately 40 nL in total with 30 injections, resulting in a penetration depth of approximately 2 mm. The spatial distribution of the Allura Red contained injectate further suggested that the injected solution could diffuse through the surrounding dermal matrix, potentially increasing exposure of axons located within these predefined pathways. However, direct transport of the injectate into the channels was not quantitatively demonstrated and therefore requires further investigation.

Overall, these results demonstrate that the SN-incorporated HSE can be used to evaluate neuronal response to an injectable neurotoxic stimulus. More importantly, NFJI enabled RTX delivery into the HSE construct and induced substantial axonal retraction without producing obvious epidermal disruption, highlighting the potential of this platform for evaluating the neural and tissue responses to injectable compounds and their delivery methods.

### 3.6. Application of SN-incorporated HSEs for evaluating injectate neurotoxicity

To further demonstrate the potential of the SN-incorporated HSE for evaluating neural and tissue responses to clinically relevant injectable compounds, lidocaine hydrochloride was selected as a representative local anesthetic.

Lidocaine is widely used for local infiltration, topical anesthesia, and peripheral nerve blocks, With 1% lidocaine being commonly used for local anesthetic administration [20,64], while higher concentrations have been associated with neuronal injury and neurotoxicity [65,66]. For example, previous studies have reported substantial nerve fiber degeneration and loss of function following exposure to 4% lidocaine in a rat sciatic nerve model [67]. Therefore, 1% and 4% lidocaine hydrochloride were selected to be jet injected into the SN-incorporated HSEs to represent a clinically relevant concentration and a higher-concentration exposure, respectively.

As shown in figure 8, NFJI of 1% lidocaine hydrochloride resulted in limited effects on SN axonal outgrowth, with the longest axon length of 1115.53 ± 77.51 µm, comparable to that of the PBS jet-injection control (1143.60 ± 195.80 µm). Increasing the lidocaine concentration to 4% resulted in a reduction in the longest axon length to 808.14 ± 31.55 µm. However, this difference did not reach statistical significance. In both lidocaine groups, no obvious wound formation was observed in the epidermal layer. These findings suggest that 1% lidocaine did not produce an apparent adverse effect on SN axonal outgrowth, whereas the higher 4% concentration showed a tendency of reduced axonal extension. Together, these results further demonstrated that the SN-incorporated HSE can be utilized to evaluate the neural and epidermal responses to injectable compounds delivered by NFJI.

**Figure 8.**
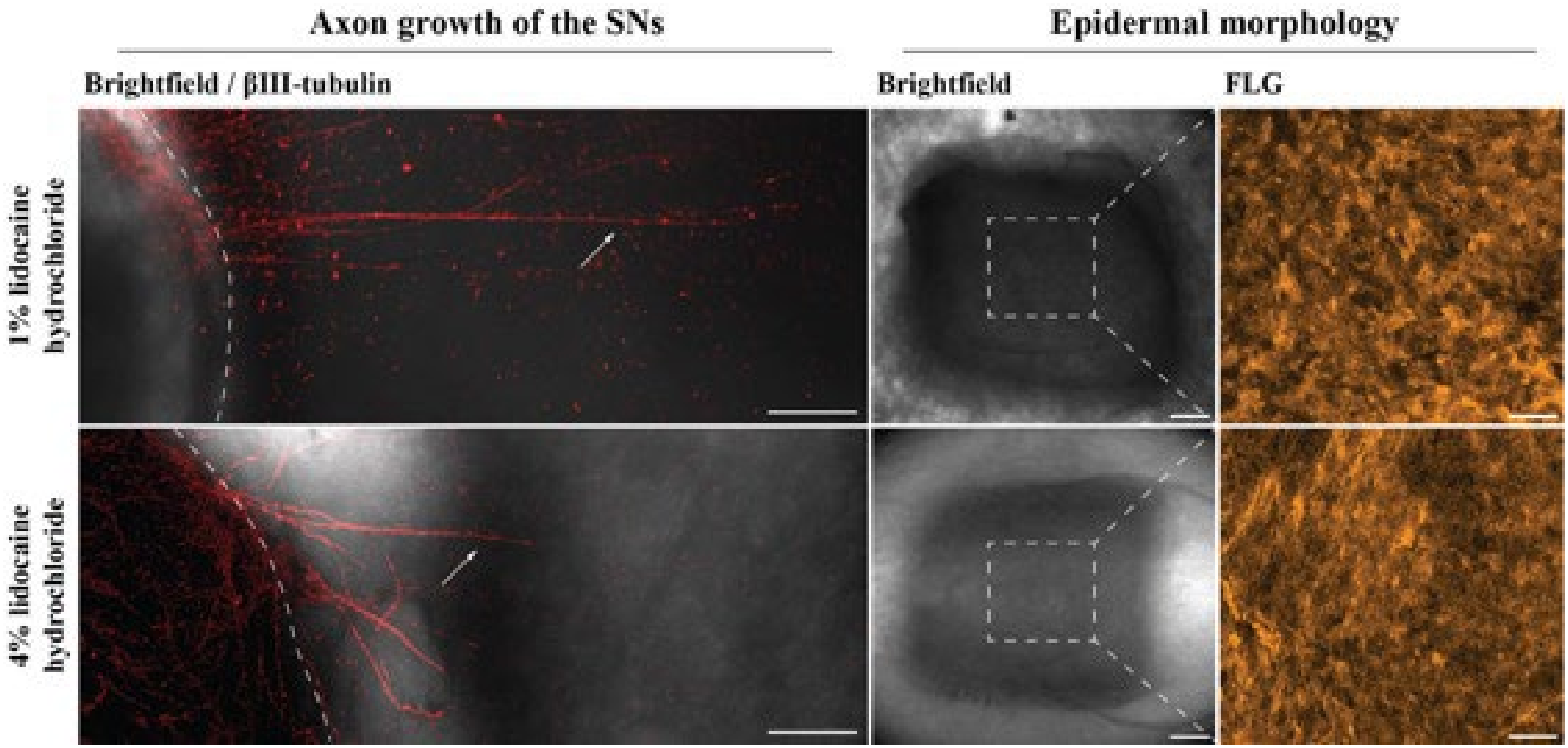
Effect of lidocaine hydrochloride delivered by NFJI on the SN-incorporated HSE. Representative images showing axonal outgrowth and epidermal morphology following NFJI of 1% and 4% lidocaine hydrochloride. Neuronal axons were labeled with βIII-tubulin, and FLG was used to assess epidermal morphology. Brightfield images show the epidermal surface formed on the gel. White arrows indicate the longest axons extending, and dashed boxes indicate regions enlarged for FLG staining to visualize epidermal morphology. Scale bars are 200 µm (βIII-tubulin and FLG), and 500 µm (brightfield).

The route of compound delivery is an important consideration when evaluating neural responses in a skin model. The comparison of topical, needle, and NFJI administration in this study illustrates that the route of delivery can influence how the compound reaches embedded sensory axons, while also presenting the degree of epidermal disruption. Topical RTX administration resulted in a limited neuronal response, likely due to the restricted penetration into the deeper dermal compartment, whereas needle injection provided direct access to the dermis but caused mechanical injury to the epidermis. NFJI offers a distinct balance between these two approaches by enabling the compound to reach deeper tissue while preserving overall epidermal integrity. The combination of the SN-incorporated HSE with NFJI system therefore provides a clinically relevant platform for investigating compound–nerve interactions while simultaneously assessing tissue responses. Following validation of the skin chip using RTX as a potent neuronal stimulus, its utility was further demonstrated using lidocaine, a widely used local anesthetic. The relatively limited response to the clinically relevant 1% concentration and the tendency toward greater axonal reduction at 4% suggest that the skin chip has potential for detecting concentration-dependent neural responses to local anesthetics, although a broader concentration testing range will be required to establish a definitive dose–response relationship. Importantly, the ability to assess sensory axonal responses together with epidermal integrity within the same model provides an advantage over conventional 2D neuronal cultures, in which compound effects on the surrounding skin tissue and the influence of the delivery route cannot be readily evaluated.

## 4. Conclusion

In this study, human iPSCs were differentiated into SNs and incorporated into a HSE containing a differentiated epidermis, fibroblast-containing dermis, and axonal growth. This platform enabled spatially guided axonal extension within a 3D skin construct and allowed neural and epidermal responses to be evaluated following topical, needle, and needle-free jet administration of RTX. The platform was further applied to needle-free delivery of lidocaine hydrochloride with different concentrations, demonstrating its potential for evaluating neural responses to injectable compounds. Collectively, this study establishes a straightforward and reproducible human skin platform that integrates spatially guided sensory axons with anesthetic-relevant compound delivery, providing a useful tool for investigating the interactions between injectable compounds, delivery routes, and cutaneous neural and tissue responses. Future studies could extend this platform to larger and spatially distributed delivery areas and explore more biofabricated guidance patterns to reproduce the heterogeneous organization of cutaneous sensory networks more closely.

## Acknowledgements

This work was supported by the European Research Council (ERC) under the ERC Starting Grant (StG) project OviChip (Grant No. 101043014). H.W. was supported by the China Scholarship Council (Grant No. 202206170025). D.F.R. and S.S.C. were supported by the ERC under the Proof of Concept (PoC) project Lab-In-Skin (Grant No. 101189411). D.F.R. and A.R.C. acknowledge funding from the Dutch Research Council (NWO) under the NWO Talent Programme Vidi TTW project “Needle-free injections” (Project No. 19657). D.F.R. and A.M. acknowledge funding from the European Innovation Council (EIC) under Grant Agreement No. 101158591. The authors also thank Dr. Jelle Schoppink for his valuable input in the preparation of the needle-free injection work.

---

**Table S1.**
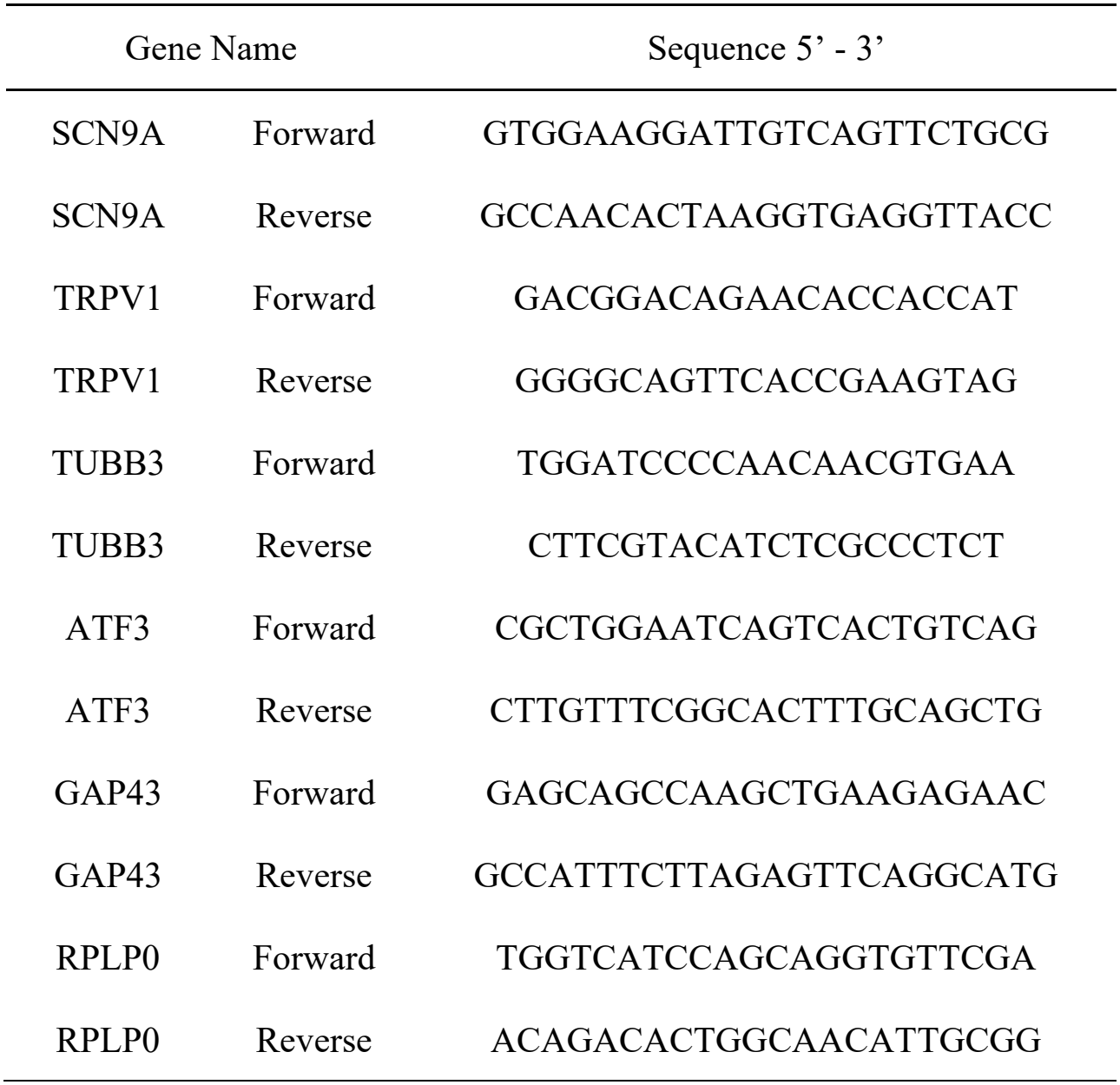
Primers used for qPCR.

**Figure S1.**
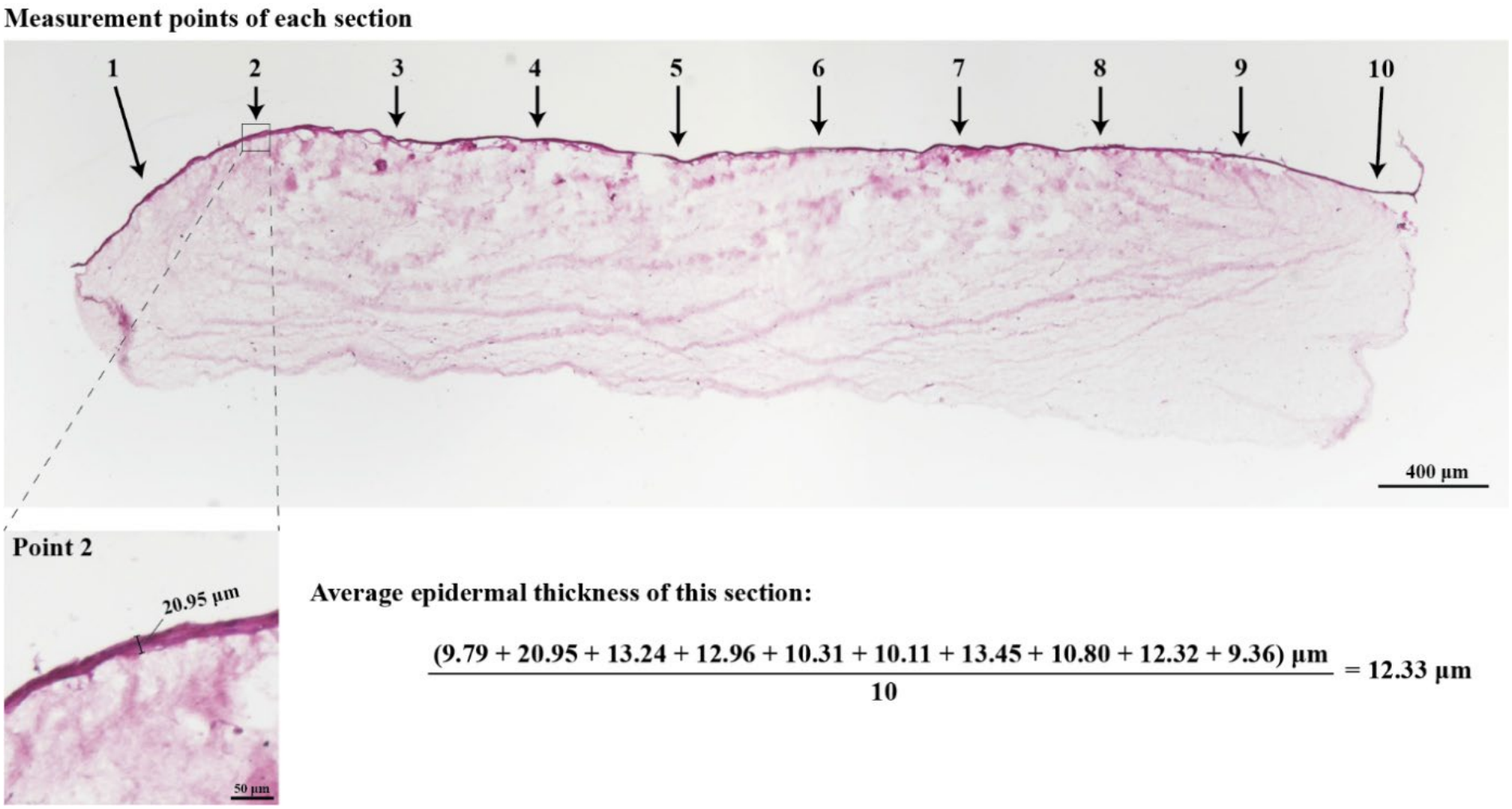
Quantification of epidermal thickness. Representative H&E-stained section of the NMM/ALIM 50:50 group illustrating the method used for epidermal thickness measurements. The epidermis was divided into nine equal segments, generating ten evenly distributed measurement points across the tissue. Epidermal thickness was measured perpendicular to the basement membrane at each location. Scale bars are 400 µm (overview) and 50 µm (enlarged view).

**Figure S2.**
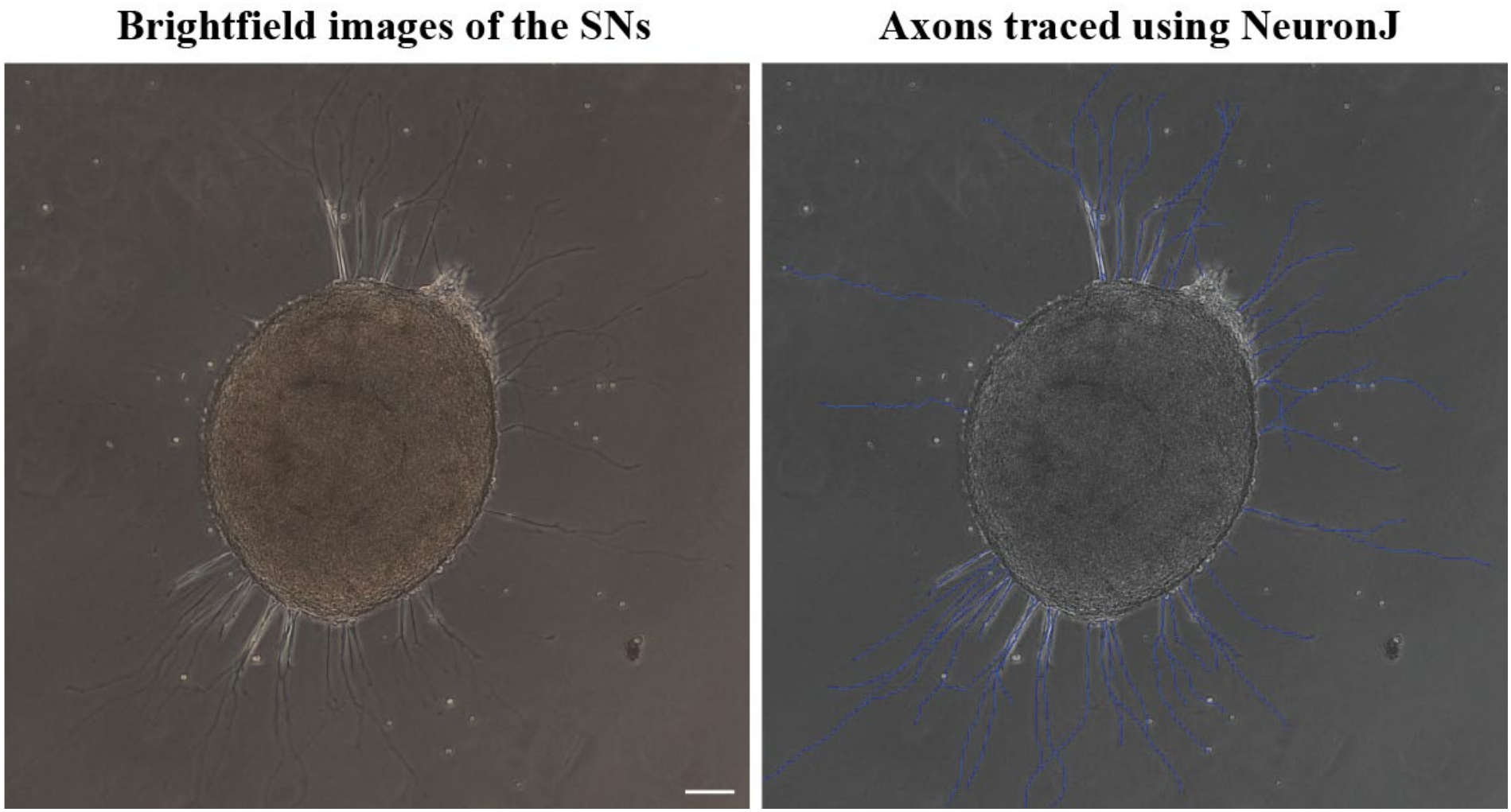
Quantification of axon length using NeuronJ. Representative brightfield image of a SN cultured in the NMM/ALIM 100:0 group showing the quantification of axonal outgrowth using the NeuronJ plugin in Fiji. All visible axons extending from the neurosphere were manually traced (blue lines), and the average axon length was calculated for each neurosphere. Scale bars are 100 µm.

**Figure S3.**
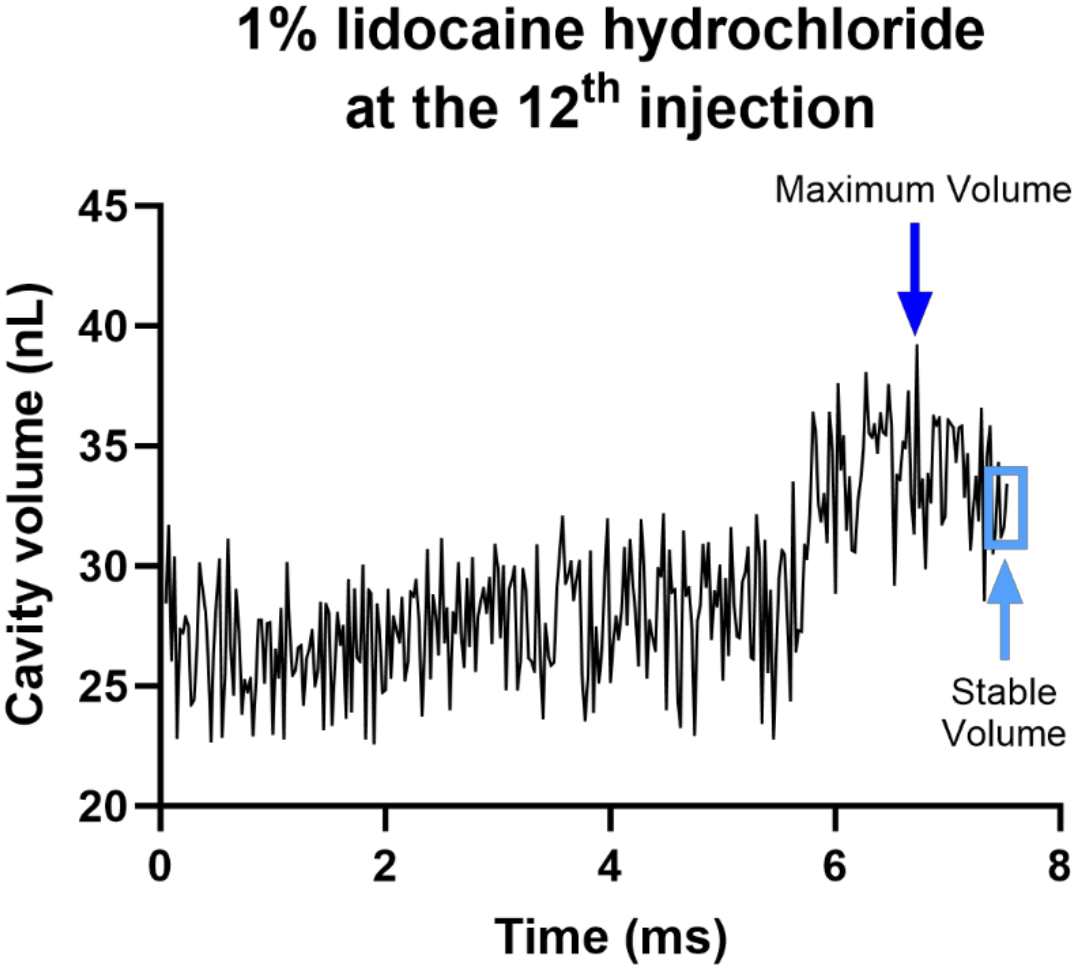
Temporal evolution of the cavity volume at the 12^th^ injection with 1% lidocaine hydrochloride in the hydrogel matrix. The cavity volume was estimated from the binarized cavity visible within the imaging plane and therefore represents the cavity generated by the injection rather than the actual volume of liquid delivered. The cavity rapidly expanded to a maximum volume of approximately 40 nL and subsequently contracted to a stable volume of approximately 32 nL. The stable cavity volume was defined as the mean volume measured over the final five analyzed frames, representing the stabilized cavity state following the transient expansion–contraction dynamics. The maximum (*V*_max_) and stable (*V*_stable_) cavity volumes were extracted for each injection event and used to characterize cavity dynamics and liquid–hydrogel interactions.

**Figure S4.**
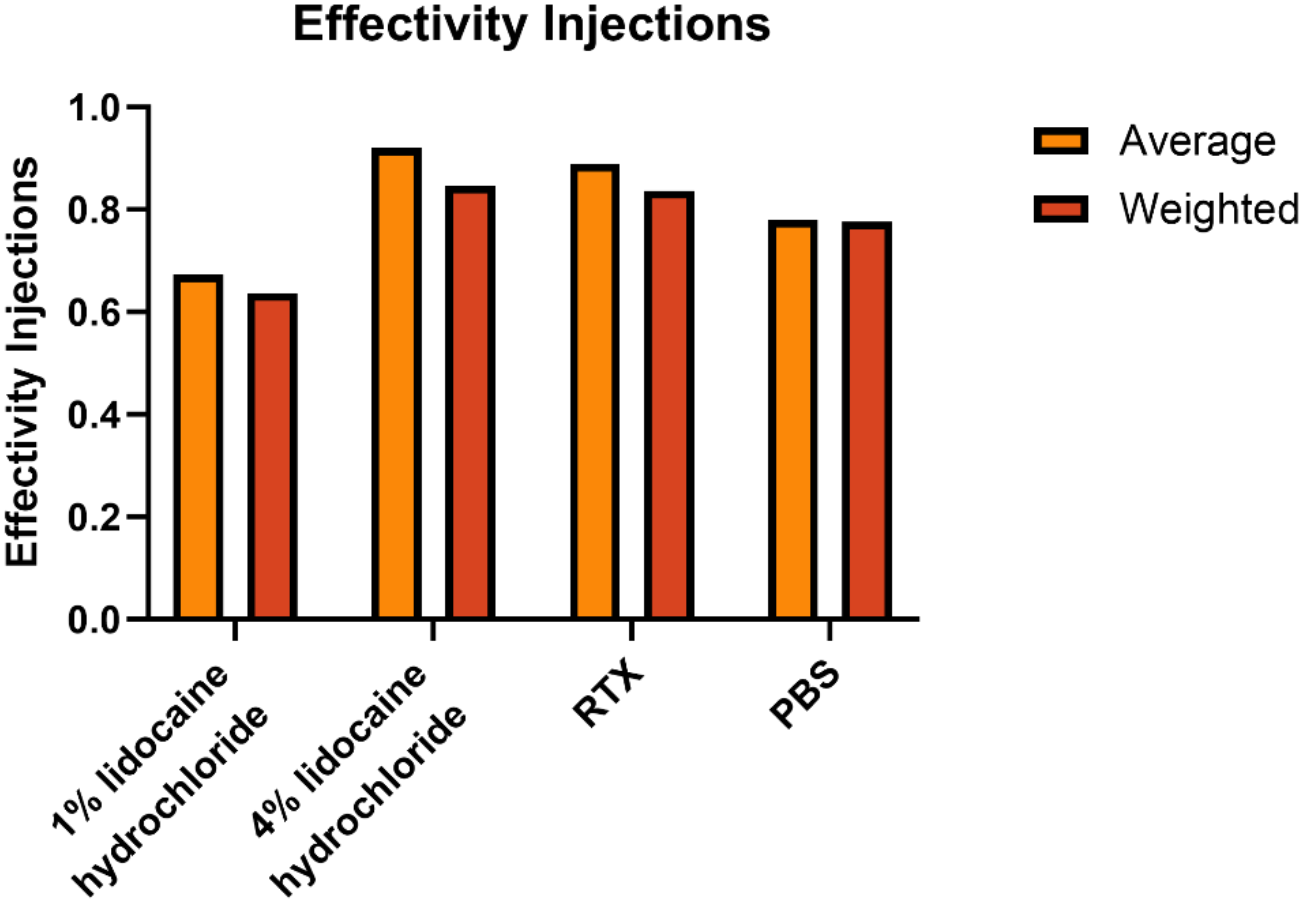
Injection efficiency across the tested conditions. Average injection efficiency for the different injectates and the weighted average injection efficiency accounting for the variable number of injections among replicates.

**Figure S5.**
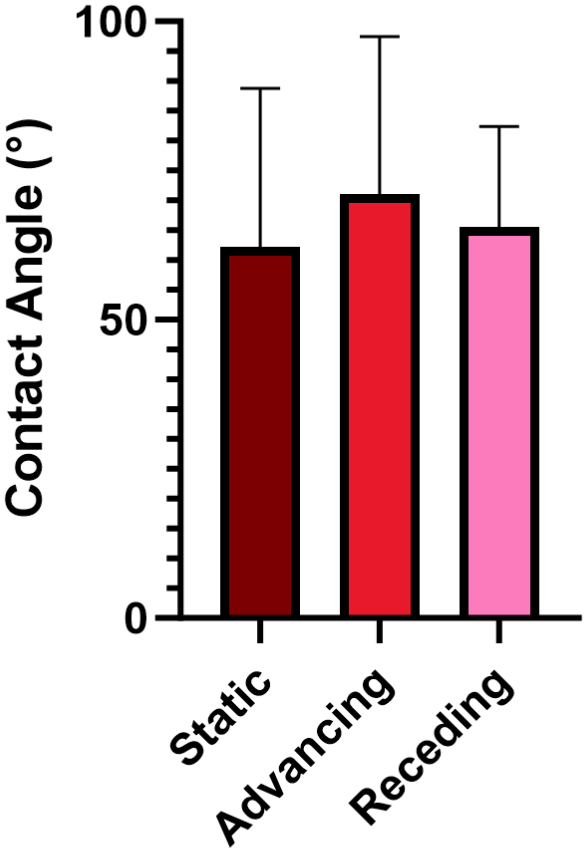
Static, advancing, and receding contact angles measured on the skin chips. The measured contact angles indicated a hydrophilic surface character. One-way ANOVA with Tukey’s multiple-comparisons post hoc test, n = 3.

**Figure S6.**
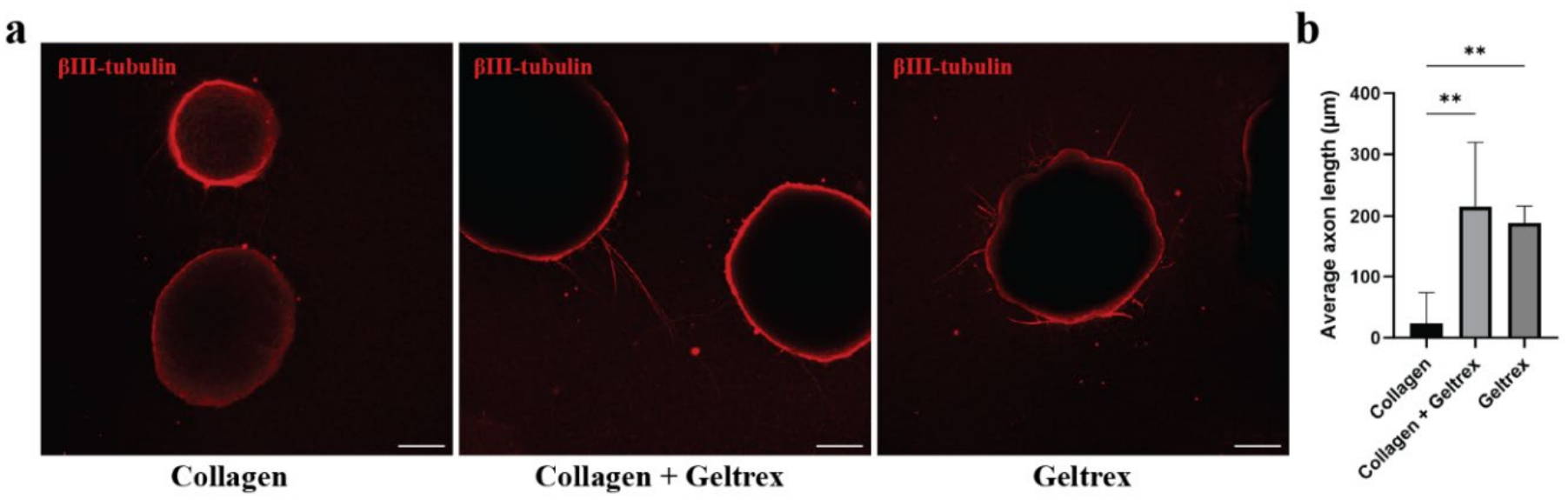
Effect of ECM composition on SNs axonal outgrowth. (a) Representative βIII-tubulin staining images of SNs cultured on collagen, collagen supplemented with 10% Geltrex, or Geltrex surfaces. (b) Quantification of the average axon length under each culture condition. Scale bars are 200 µm. ∗∗p < 0.01, ∗∗∗p < 0.001, one-way ANOVA with Tukey’s multiple comparisons post-hoc test, n = 3.

**Figure S7.**
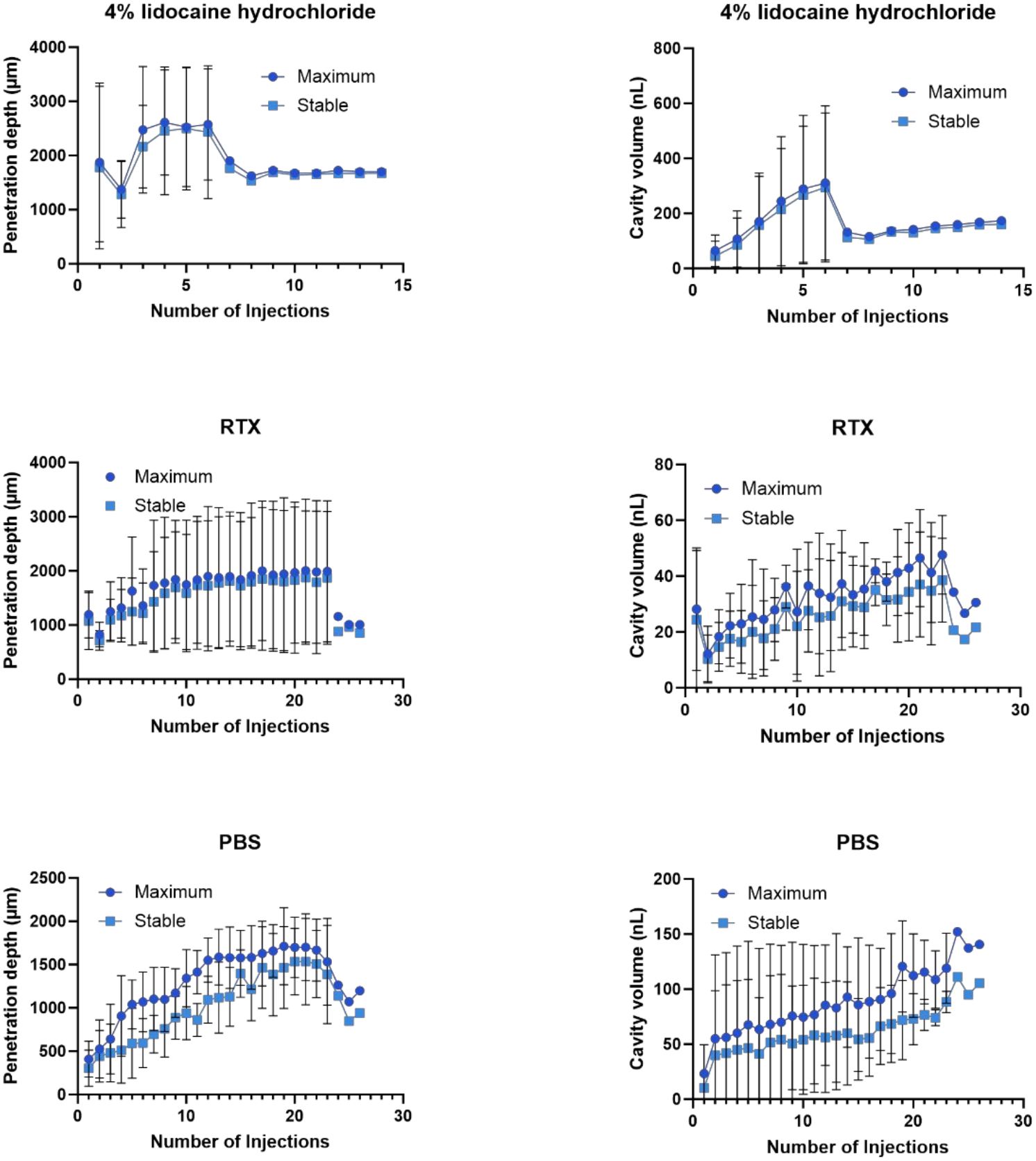
Penetration depth and cavity volume measured for 4% lidocaine hydrochloride, RTX, and PBS. Allura Red (0.1%) was added to each solution to enhance image contrast for subsequent image processing using the MATLAB-based analysis algorithm. n = 3.

**Figure S8.**
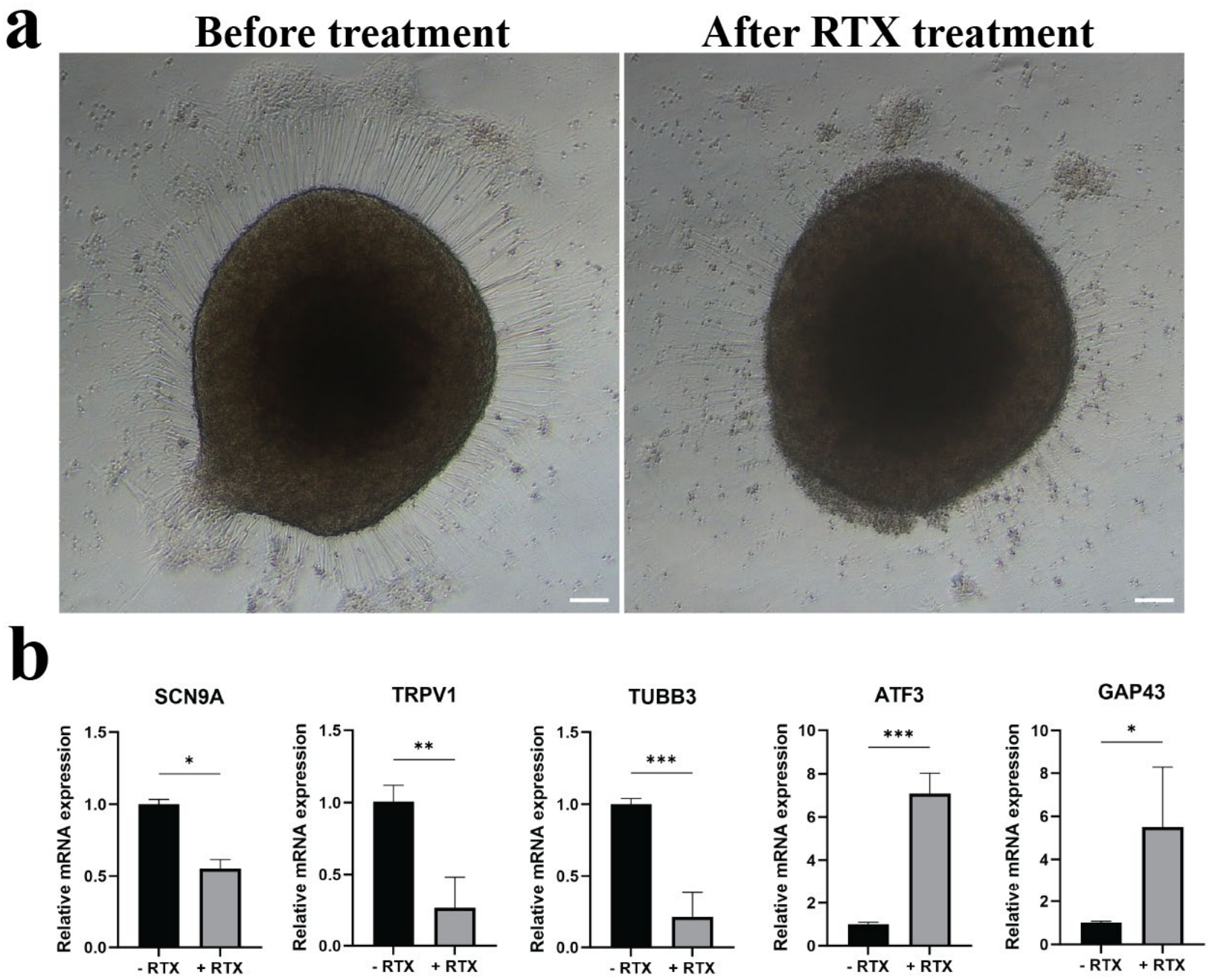
Effect of RTX exposure on SNs in two-dimensional culture. (a) Representative brightfield images of SNs before and after 24 h RTX exposure, showing changes in neuronal morphology and axonal retraction. (b) Relative mRNA expression of SCN9A, TRPV1, TUBB3, ATF3, and GAP43 in SNs following 24 h RTX exposure. Scale bars are 100 µm (a). ∗p < 0.05, ∗∗p < 0.01, ∗∗∗p < 0.001, unpaired t-test, n = 3.

**Figure S9.**
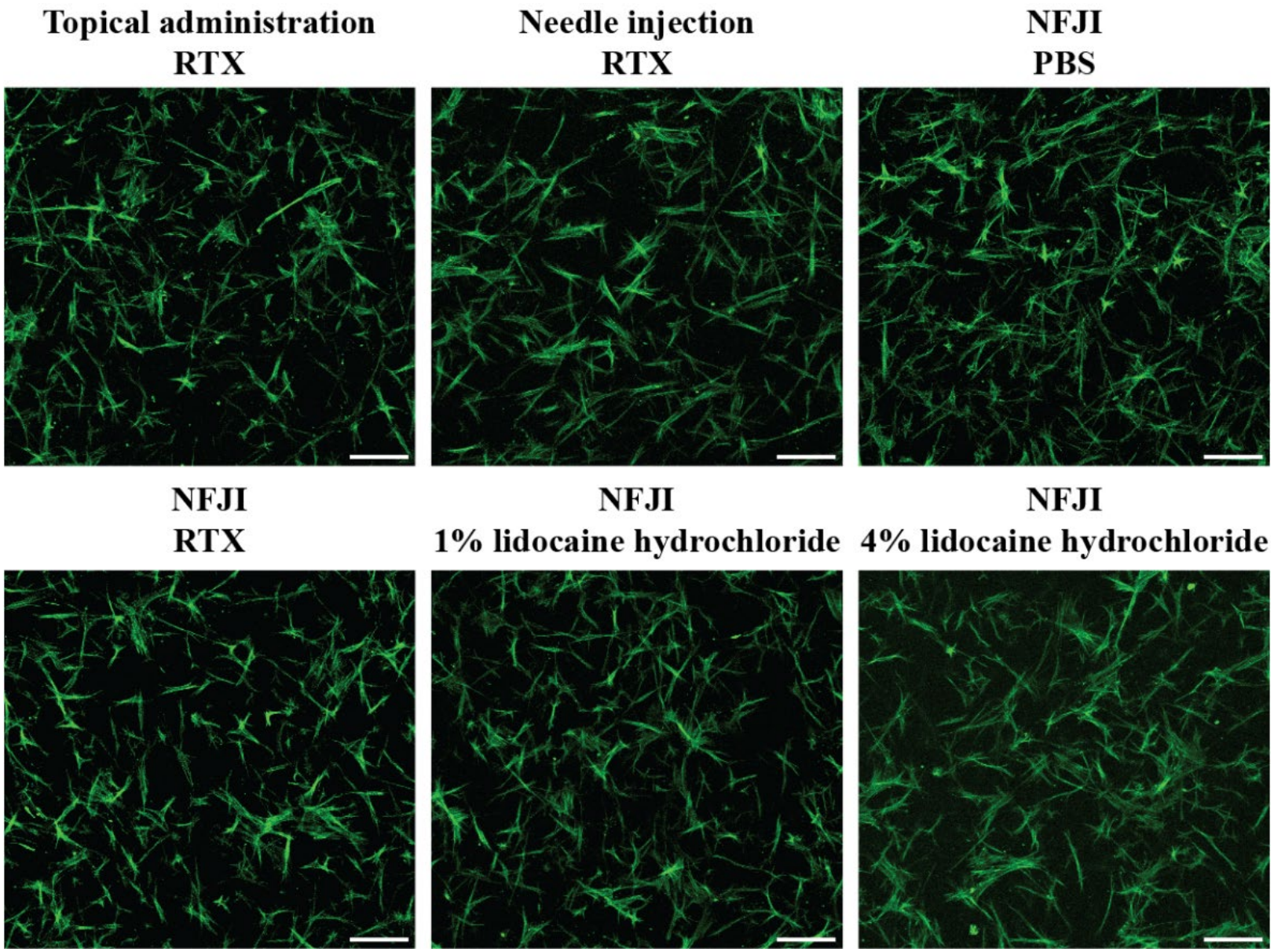
COX2 expression in HDFs following different treatment conditions. Representative immunofluorescence images showing COX-2 expression in HDFs within the dermal region beneath the epidermis following different treatment conditions. Scale bars are 200 µm.

